# ALS-associated mutations in the TDP-43 C-terminal domain alter *in vitro* aggregation kinetics but not prion-like seeding in a cell model

**DOI:** 10.64898/2026.12.14.773743

**Authors:** Lauren J. Rice, Thomas B. Walker, Siobhan C. Suters, Sienna Casolin, Luke McAlary

## Abstract

Amyotrophic lateral sclerosis (ALS) and frontotemporal dementia (FTD) are defined by neuronal inclusions primarily composed of misfolded TAR DNA-binding protein 43 (TDP-43). Under healthy conditions, TDP-43 regulates gene expression and RNA-processing in the nucleus; in disease, it mislocalises to the cytoplasm and aggregates into amyloid fibrils which can spread between cells in a prion-like manner. The kinetics of this process, effects of disease-associated mutations, and the properties of the most pathogenic amyloid species have not yet been reported. Here, we combined *in vitro* and cell-based approaches to characterize TDP-43 seeding. We found that minute amounts of preformed fibrils seed both wild-type and variant TDP-43 *in vitro*, with some mutations markedly altering the kinetics of fibrillation. In a HEK293T model stably expressing cytoplasmic TDP-43, only a small subset of internalised fibrils triggered intracellular aggregation. For some disease-associated variants, but not others, proteolytic digestion of fibrils substantially increased seeding potency, suggesting that differences in fibril cores influence their ability to propagate pathology. These findings identify mutation-specific effects on TDP-43 seeding and highlight that only a fraction of internalised fibrils drive intracellular aggregation. This work provides a mechanistic framework for understanding how TDP-43 pathology spreads, with implications for targeting early, seed-driven events in ALS and FTD.

**Statement:** This work explores the impact of mutation on the capability of TDP-43 to spread aggregation. The findings suggest that not all TDP-43 aggregates are capable of spreading disease and that a particular subset is important.

## Introduction

A major pathological hallmark of amyotrophic lateral sclerosis (ALS) and frontotemporal dementia (FTD), is the mislocalisation and deposition of TAR DNA-binding protein 43 (TDP-43) into the cytoplasm where it aggregates, forming ubiquitinated and phosphorylated inclusions (Arai et al., 2006; Neumann, 2009; Neumann et al., 2006). The mislocalisation of TDP-43 from the nucleus to the cytoplasm results in a toxic loss-of-function due to the reduced capacity of TDP-43 to perform essential RNA-processing functions (Barmada et al., 2010; Kabashi et al., 2010; Suk and Rousseaux, 2020; Xu, 2012). Additionally, cytoplasmic TDP-43 is aggregation-prone and results in a toxic gain-of-function due to the direct toxicity of cytoplasmic aggregates (Janssens and Van Broeckhoven, 2013; Kabashi et al., 2010; Scialò et al., 2025). Because of this, the specific effects of TDP-43 aggregates in disease contexts, and how to prevent and treat them remains debated.

Structurally, TDP-43 is comprised of an N-terminal domain that facilitates functional oligomerisation (François-Moutal et al., 2019), tandem RNA-recognition motifs (RRMs) (Kuo et al., 2009), and a C-terminal intrinsically disordered low-complexity domain (LCD) that contains most disease-associated mutations (Dang et al., 2025; François-Moutal et al., 2019). The TDP-43 LCD is a functional prion-like domain enriched with glutamine, asparagine, tyrosine, serine, and glycine (King et al., 2012). Additionally, the LCD is also pathologically prion-like (McAlary et al., 2019), as it is capable of forming amyloid fibrils (Arseni et al., 2022; Babinchak et al., 2019; Jiang et al., 2013; Li et al., 2021), that can seed the aggregation of naïve TDP-43 *in vitro, in cyto,* and *in vivo* (Furukawa et al., 2011; Nonaka et al., 2013; Porta et al., 2018). In line with this, the TDP-43 LCD is a major component of amyloid fibrils extracted from post-mortem cases of TDP-43-associated disease (Arseni et al., 2024, 2022).

Amyloid fibril formation is a heterogeneous, stochastic process which produces polymorphic structures (Cao et al., 2019; Close et al., 2018; Klement et al., 2007; Kollmer et al., 2019; Sharma et al., 2024; Yang et al., 2022). It is possible that the polymorphic nature of amyloid fibril formation is responsible for variations in the specific disease a patient is diagnosed with, the time of onset, and progression (Graves et al., 2023; Pongrácová et al., 2024; Walker, 2016). For example, recent work has revealed that there are distinct TDP-43 polymorphs between patients with different subtypes of FTD, as well as ALS (Arseni et al., 2023; Porta et al., 2021), suggesting that ‘strains’ of TDP-43 fibrils also influence disease phenotype. Additionally, the mechanical properties of fibrils are highly influential to their seeding capacity, as stiffer fibrils are more likely to fragment, producing more fibril ends from which growth can occur from (Lamour et al., 2017).

Furthermore, the structure of amyloid fibrils and the kinetics of fibril formation are impacted significantly by surrounding molecules and genetic mutations (Garg and Bhat, 2022; Jiang et al., 2013; Lim et al., 2016; Schmidt et al., 2019). In line with this, TDP-43^LCD^ fibril formation can be inhibited by molecular chaperones *in vitro* (Walker et al., 2026). Meanwhile, point mutations within the TDP-43^LCD^ are less explored but may impact the aggregation propensity of TDP-43 (Jiang et al., 2016; Johnson et al., 2009; Nishino et al., 2019), as well as the resulting amyloid fibril structure (Jiang et al., 2013; Li et al., 2021). Thus, mutations in this region may have an impact on disease progression and severity (Buratti, 2015; Pesiridis et al., 2009). For example, TDP-43^LCD^ variants such A382P (Camdessanché et al., 2011; Daoud et al., 2009), G335D (Corrado et al., 2009; Dang et al., 2025; Jiang et al., 2016), and W385G (Millecamps et al., 2010) are associated with TDP-43 disease, however, we do not understand the effect these mutations have on TDP-43^LCD^ fibril formation or their capability to seed naïve TDP-43 aggregation.

In order to address this question, we used a combination of *in vitro* and *in cyto* techniques to assess the seeding capacity of several TDP-43^LCD^ variants, including G335D, A382P, and W385G, finding that all of these variants produce amyloid fibrils, with unique kinetics that do not cross-seed wild-type TDP-43^LCD^ *in vitro*. We further investigated the effect of TDP-43^LCD^ seed fragmentation and concentration on seeding *in vitro* and *in cyto*. In doing so, we found that seed particle concentration does influence the seeding of TDP-43^LCD^ fibrils *in cyto*, however batch variation remains a challenge for the usage of *in vitro* derived fibrils in cell seeding assays. Moreover, we found that only a small proportion of fibrils taken up by cells cause seeding to occur, and that partial proteolytic digestion of TDP-43 fibrils increases the seeding capacity between the fibril core of disease-associated TDP-43^LCD^ variants, corroborating recent work using full length TDP-43 (Kumar et al., 2023). Overall, our work supports the idea that TDP-43 proteinopathies are prion-like disorders and suggests that our examined TDP-43 variants do not overly affect prion-like seeding of TDP-43.

## Methods

### Antibodies table

**Table 1.**
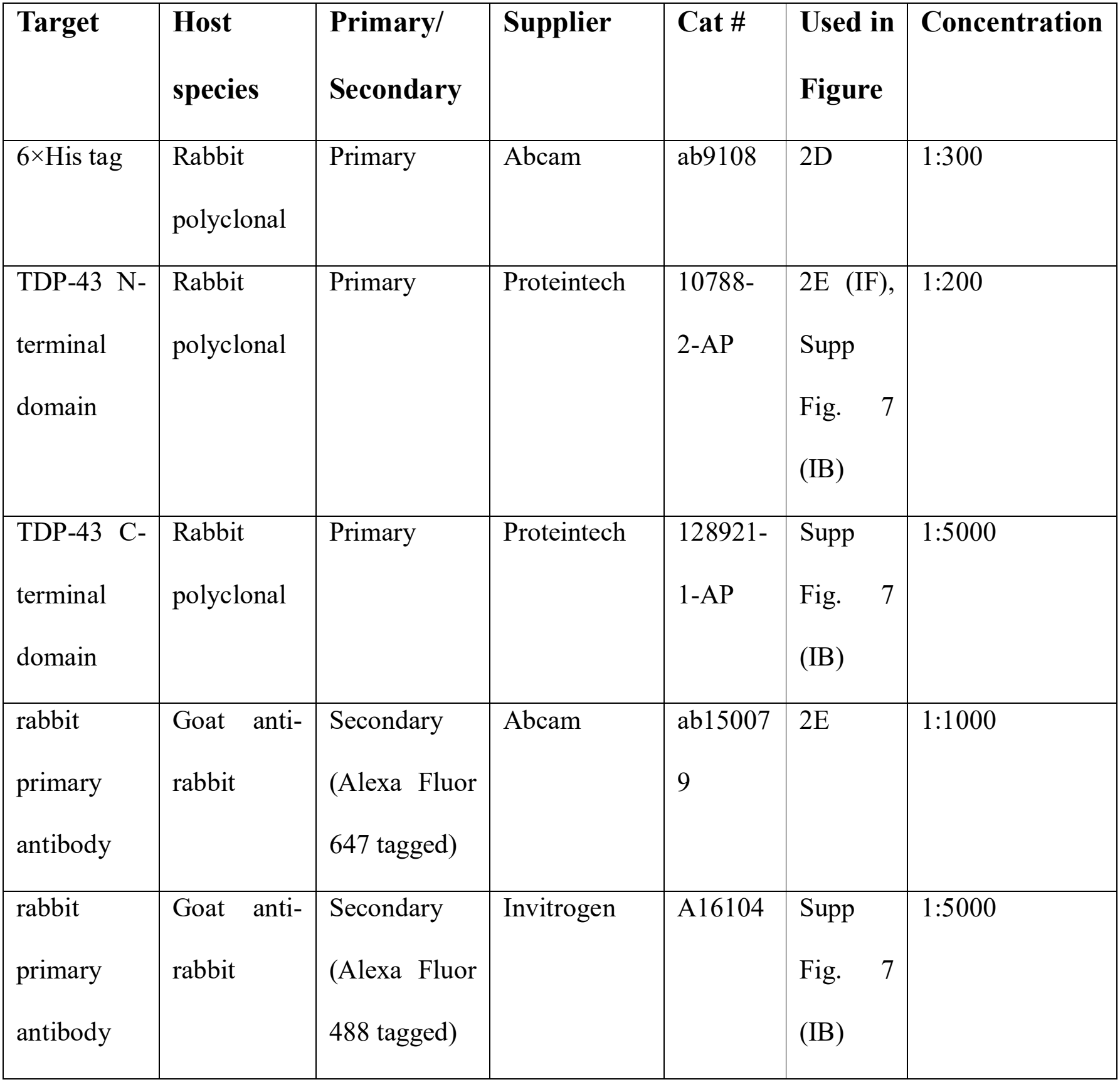
List of antibodies used for immunofluorescence (IF) and immunoblotting (IB)

| **Target** | **Host species** | **Primary/ Secondary** | **Supplier** | **Cat #** | **Used in Figure** | **Concentration** |
|---|---|---|---|---|---|---|
| 6×His tag | Rabbit polyclonal | Primary | Abcam | ab9108 | 2D | 1:300 |
| TDP-43 N-terminal domain | Rabbit polyclonal | Primary | Proteintech | 10788-2-AP | 2E (IF), Supp Fig. 7 (IB) | 1:200 |
| TDP-43 C-terminal domain | Rabbit polyclonal | Primary | Proteintech | 128921-1-AP | Supp Fig. 7 (IB) | 1:5000 |
| rabbit primary antibody | Goat anti-rabbit | Secondary (Alexa Fluor 647 tagged) | Abcam | ab150079 | 2E | 1:1000 |
| rabbit primary antibody | Goat anti-rabbit | Secondary (Alexa Fluor 488 tagged) | Invitrogen | A16104 | Supp Fig. 7 (IB) | 1:5000 |

#### Plasmids

Plasmids (pJ411 plasmid backbone) for bacterial expression of TDP-43^LCD^ with N-terminal 6×His tag followed by a TEV cleavage site with wild-type (WT) or G335D backgrounds were a kind gift from Professor Nicolas Fawzi (Conicella et al., 2016) (Brown University, USA). Variants A382P and W385G were designed in-house and generated via site-directed mutagenesis by Genscript (New Jersey, USA).

Plasmid for the generation of TDP-43^dNLS^-TagGFP2 lentivirus was a kind gift from Professor Adam Walker (University of Sydney, Australia). Lentiviral packaging plasmids were from Addgene (pMDL (#12251), vSVG (#8454), and RSV (#12253)).

#### Expression and purification of recombinant TDP-43 low complexity domain

TDP-43^LCD^ protein was extracted and purified from bacteria as previously described (Walker et al., 2026). TDP-43^LCD^ plasmids were transformed into chemically competent *E. coli* BL21-DE3 cells. A single colony was used to generate starter cultures of 10 mL 2× yeast tryptone (2YT) media containing 50 µg/mL kanamycin at 37 °C overnight. The next morning, the entire overnight culture was added to 1 L of 2YT media with 50 µg/mL kanamycin which was incubated at 37 °C shaking at 200 rpm until the optical density reached 0.6. IPTG was added to a final concentration of 0.5 mM and incubated for an additional 6 h at 37 °C with shaking (200 rpm). Bacteria were harvested via centrifugation at 10,000 × *g* for 10 min and pellets frozen at −20 °C overnight.

The next day, pellets were defrosted on ice and resuspended in cell lysis buffer (20 mM Tris HCl, 500 mM NaCl, 20 mM imidazole, pH 8.0, containing protease and phosphatase inhibitor cocktail (Thermo Fisher Scientific), lysozyme (600 µg/mL), DNase (4 µg/mL) and PMSF (16 mM); 25 mL per pellet). The lysate was then incubated at 37 °C with gentle rocking for 30 min before probe sonication at 40% amplitude (5 rounds of 20 s on, 30 s off) on ice. Insoluble material was separated via centrifugation (40,000 x *g,* 20 min, 4 °C) and the supernatant was decanted.

To wash the pellet, it was resuspended in lysis buffer (20 mM Tris HCl, 500 mM NaCl, 20 mM imidazole, 2% (v/v) Triton-X 100, pH 8.0) and pelleted again (40,000 x *g,* 20 min, 4 °C).

This wash step was repeated three times, keeping the pellet each time. Following the third round of centrifugation, the pellet was resuspended in freshly prepared denaturing buffer (20 mM Tris, 500 mM NaCl, 20 mM imidazole, 8 M urea, pH 8.0) at 4 °C overnight with gentle stirring. The next day, the urea-soluble material was clarified via centrifugation (30,000 x *g,* 30 min, 4 °C), and the supernatant was sterile filtered (0.22 µm) immediately prior to chromatography.

The clarified filtered lysate was loaded onto a HisTrap^TM^ (Cytiva) IMAC column pre-equilibrated with binding buffer (20 mM Tris, 500 mM NaCl, 20 mM imidazole, 8 M urea, pH 8.0). The column was washed with 10-15 column volumes of binding buffer to remove any unbound bacterial proteins, prior to eluting the TDP-43^LCD^ in a gradient of 20 mM to 500 mM imidazole over 10 column volumes. Fractions were analysed by SDS-PAGE and those that were > 95% pure were pooled, aliquoted and flash-frozen using liquid nitrogen prior to storage at −80 °C).

#### Generation and preparation of TDP-43 seeds

##### Buffer exchange of TDP-43^LCD^

Immediately prior to experiments, monomeric TDP-43^LCD^ and variants were buffer exchanged out of HisTrap elution buffer via Zeba Spin 7kDa MWCO desalting columns (ThermoFisher Scientific) pre-equilibrated with fibrillation buffer (20 mM MES, pH 6.0). Samples were eluted from desalting columns directly into low protein binding tubes (Thermo Scientific). The molar protein concentration was determined via absorbance at 280 nm immediately after buffer exchange, using a molar extinction coefficient of 13980 M^-1^cm^-1^ for W385G, and 19480 M^-1^cm^-1^ for all other variants. Samples were immediately diluted to a working concentration of 40 µM to avoid spontaneous fibrillation or phase separation due to high protein concentrations.

##### Generating TDP-43^LCD^ seeds

Seeds were generated by incubating 15 µM TDP-43^LCD^ monomer in NonBinding microplates (Greiner Bio-One) for 24 h at 37 °C in fibrillation buffer, with 30 s shaking (200 rpm) every 5 min to generate amyloid fibrils. After 24 h incubation, fibrils were harvested from the microplate into low-binding microtubes. Where required, the resulting fibrils were probe sonicated for the required time (10% amplitude, 5 s on, 5 s off) to fragment fibrils into ‘seeds’; the probe sonicator used was an Ultrasonic Processor with the tapered micro-tip attachment (Sigma-Aldrich).

##### Fractionation of TDP-43 seeds

To separate large, insoluble TDP-43^LCD^ seeds from smaller, soluble oligomers, seed preparations were fractionated via mild centrifugation (400 x *g*, 5 min). The supernatant was removed and used as the ‘soluble’ fraction, and the pellet was resuspended in the same volume of 20 mM MES (pH 6.0) and used as the ‘pellet’ or ‘insoluble’ fraction.

##### Quantification of TDP-43 particle concentration

Seed preparations were thoroughly mixed via pipetting to ensure homogenous distribution of particles in solution. A sample from each fibril preparation was diluted 10-fold into water containing 10 µM Thioflavin-T (ThT). Three separate 2 µL samples were taken from the diluted seed preparation and allowed to dry on a clean glass coverslip, before imaging for visible, ThT-positive particles using a DMi8 epifluorescent microscope (Leica, Germany) with a 40× air objective. 4 images were taken per 2 µL sample and all particles were detected via a custom CellProfiler (Carpenter et al., 2006) pipeline which identified particles via fluorescence intensity thresholding (https://doi.org/10.5281/zenodo.24296497). The number (count) and area (in pixels) of particles in each sample was quantified, and the concentration of particles in the original, undiluted sample was back calculated based on this value and used for downstream particle equalisation. Importantly, particle concentrations were calculated on the same day that cells were treated with seeds.

##### Fluorescent labelling of TDP-43 seeds

Sodium bicarbonate (pH 8.3) was added to seed preparations to a final concentration of 100 mM and mixed prior to the addition of Atto647 NHS ester (Sigma-Aldrich) at a ratio of 10 fluorophores for every amyloid particle in solution (based on the particle concentration as described). Samples were incubated in the dark at room temperature for 30 min with gentle rocking. Labelled seeds were separated from free fluorophore via centrifugation (20,000 × *g,* 30 min, 4 °C). Any remaining unbound free fluorophore was removed by washing the pellet twice, resuspending the labelled seeds in sterile water, mixing thoroughly via pipetting, and repeating centrifugation (20,000 × *g,* 30 min, 4 °C). Finally, labelled seeds were resuspended in the original volume of 20 mM MES (pH 6.0) and probe sonicated (10% amplitude) for 1 s to break apart any large particles that formed because of centrifugation. Successful labelling and particle concentration was determined as per ‘Quantification of TDP-43 particle concentration’.

##### Partial proteolysis of TDP-43^LCD^ fibrils

Proteinase-K (in 50 mM Tris-HCl, 10 mM CaCl_2_, pH 8.0; Promega) was added to ∼250 µg/mL unsonicated TDP-43^LCD^ fibrils to a final concentration of 2.6 µg/mL. Samples were incubated at 37 °C for 30 min before quenching the reaction by the addition of PMSF to a final concentration of 5 mM. Digested fibrils were separated from soluble (digested) material and buffer exchanged by centrifugation (20,000 x *g,* 1 h, 4 °C), washed with 1× phosphate buffered saline (PBS) and finally resuspended in the same volume of 20 mM MES (pH 6.0). Both ‘unsonicated’ fibrils (original, untreated fibril sample) and proteinase-K-digested fibrils were then probe sonicated for 1 s to alleviate any major clumping that occurred due to centrifugation. Grids were prepared for transmission electron microscopy (TEM) on the same day as digestion, and cell-seeding with these samples were performed the following day.

### Immunoblotting fractionated TDP-43 seeds

Whole, insoluble, or soluble fractions of TDP-43 WT or variant seeds were first prepared for SDS-PAGE by adding reducing 4x SDS-PAGE sample buffer (250mM Tris-HCl, 8% (w/v) SDS, 40% (v/v) glycerol, 0.02% (w/v) bromophenol blue, 5% (v/v) 2-mercaptoethanol) at a 1:4 ratio (buffer : sample). Samples were boiled for 5 min at 95 **°**C prior to loading 20 µL into each well of 18-well, 4–20% Criterion™ TGX Stain-Free™, Any-kDa precast SDS-PAGE gels (Bio-Rad, Australia); gels were electrophoresed at 150V for 50 min. Following electrophoresis, protein was transferred to a polyvinylidene fluoride (PVDF) membrane (Thermo Fisher Scientific) via western transfer at 100 V for 1 h on ice. Membranes were then blocked using 5% (w/v) skim milk in tris-buffered saline with 0.1% (v/v) Tween 20 (TBST), with gentle rocking for 1 h at room temperature (RT). Following blocking, membranes were incubated with primary antibody (see Table 1) in 5% (w/v) skim milk/TBST overnight. The following day, the membrane was washed 3x 10 min in TBST to remove unbound primary antibody, and then incubated with secondary antibody in 5% (w/v) skim milk in TBST and incubated on the membrane for a further 1 h with gentle rocking at RT. Following 3x 10 min further washes using TBST, the blot was activated with Clarity™ Western ECL Substrate (Bio-Rad) and imaged for chemiluminescence signal.

#### Thioflavin-T aggregation assays

The aggregation and seeding of TDP-43^LCD^ WT and variants was monitored via ThT assay. All microplates used were black, clear bottomed, and NonBinding (Greiner Bio-One). Monomeric TDP-43^LCD^ was buffer exchanged into fibrillation buffer as described above, protein concentration was determined and diluted to 15 µM in 20 mM MES (pH 6.0) fibrillation buffer containing 25 µM ThT. Where seeding was being assessed, 3% (v/v) seeds were also added to the solution; for self-seeding experiments seeds and monomer of the same variant were mixed, and for cross-seeding conditions TDP-43^LCD^ WT monomer was combined with seeds formed by each of the different TDP-43^LCD^ variants. Samples were thoroughly mixed and dispensed in triplicate into the microplate (Greiner, Germany). The plate was sealed and equilibrated to 37 °C within the plate-reader (FLUOstar Optima plate reader; BMG Lab Technologies, Melbourne, Australia) for 15 min, before 24 h incubation at 37 °C with 30 s double orbital shaking at 200 rpm prior to each new cycle (every 5 min). The ThT fluorescence was read each cycle using excitation and emission filters at 440/490 nm respectively.

### Data analysis - ThT aggregation assays

#### Background correction, curve-fitting and plotting

The change in fluorescence over time was calculated for each well, and then technical triplicates were averaged. To correct for any background signal, the change in fluorescence of a sample containing buffer and ThT alone (no protein) was subtracted at each timepoint from every sample containing monomer and/or seeds. The corrected change in fluorescence was fit with a Boltzmann-Sigmoid function in custom-written python scripts using the SciPy package (Virtanen et al., 2020) in order to extract the length of lag-phase for each sample. Lag-phases were compared between samples using a one-way ANOVA with Tukey’s HSD, also implemented using the SciPy package. Statistical significance was defined as a p-value < 0.05.

#### Kaplan-Meier analysis

For Kaplan-Meier analysis, 30 wells of monomeric TDP-43^LCD^ from each variant were fit to a Boltzmann-Sigmoid function and the lag-phase extracted, as described above. The extracted lag-phase duration for each well was used as the event time in Kaplan-Meier analysis, which was performed in custom-written scripts using the ‘lifelines’ python package (Davidson-Pilon, 2024), from which median lag times for each variant were estimated. Pairwise comparisons between variants were performed using the log-rank test in the ‘lifelines’ package. The resulting p-values were corrected for multiple comparisons using the Benjamini–Hochberg false discovery rate procedure (FDR) (Benjamini and Hochberg, 1995), implemented via the ‘statsmodels’ python package (Seabold and Perktold, 2010). Statistical significance was defined as an FDR-adjusted p-value < 0.01.

#### Cell Culture, maintenance and imaging

##### Cell Culture

Human embryonic kidney cells (HEK293T) were cultured growth media (high glucose Dulbecco’s modified Eagle’s medium (DMEM) with 10% (v/v) heat-inactivated foetal bovine serum (Bovagen)). HEK293T cells were passaged when confluent by first washing cells with serum-free DMEM before lifting them using dissociation reagent (0.25% trypsin, 0.02% EDTA) (Invitrogen). The cells were then pelleted via centrifugation (5 min, 300 × *g*) and resuspended in fresh, pre-warmed growth media and seeded at 30% confluency into relevant culture plates to be treated after 24 h incubation at 37 °C in a humidified incubator with 5 % atmospheric CO_2_.

### Generation of stable TDP-43^dNLS^-TagGFP2 HEK-293T cell line

#### Generation of lentivirus

HEK-293T cells at 70-80% confluency were transfected with plasmid DNA encoding TDP-43^dNLS^-TagGFP2, pMDL, pRSV, and vSVG at a ratio of 4:2:1:1, respectively (0.5 µg/0.25 µg/0.125 µg/0.125 µg total DNA amount) using Lipofectamine3000 (ThermoFisher Scientific) as per the manufacturer’s instructions. After 5 hours incubation, the media was discarded and replaced with fresh growth media. The media (viral supernatant) was removed from the cells every 24 h for 3 days and stored at 4 °C. After 3 days, the viral supernatant was combined and the cells were discarded. The viral supernatant was centrifuged for 2 min at 300 xg to pellet any debris or contaminating cells, and the supernatant was used to transduce HEK-293T cells on the same day as the final collection.

#### Lentiviral transduction and selection for transduced cells

HEK293T cells at 70-80% confluency were infected with lentivirus containing the TDP-43^dNLS^-TagGFP2 gene by replacing culturing media with viral supernatant diluted 1:2 with fresh growth media, and incubated for 72 h. Following incubation, the viral supernatant was removed, and the cells were washed with fresh media, before re-seeding the cells in growth media not containing any virus. Cells were incubated for a further 48 h with complete media changes every 24 h, at which point the transduced cells were again washed in growth media, pooled and expanded into cell culture flasks for maintenance.

Once the cells had recovered from transduction, they were seeded at 30% confluency into cell culture plates in growth media supplemented with puromycin (2 µg/mL) to select for cells which had successfully integrated the gene of interest. Puromycin media was refreshed after 48 h and incubated for a further 48 h, before washing the cells with growth media and re-seeding them into a cell culture flask to recover from antibiotic selection. When the cells reached 100% confluency, they were pelleted as described above, and resuspended in 2 mL of cell sorting buffer (1× PBS, 2% FBS, 1× penicillin/streptomycin (PenStrep) solution (Sigma-Aldrich)) in preparation for collection of the TagGFP2-positive colonies (those which had been successfully transduced) via fluorescence activated cell sorting (FACS) (Bonner et al., 1972). Cell sorting was performed using a Sony MA900 which collected the top 10% of all TagGFP2-expressing cells (16,000 cells). All TagGFP2-positive cells were immediately pelleted via centrifugation (300 × *g,* 5 min) and returned to warmed growth media containing 1× PenStrep and incubated for 3 days. After 3 days, the media was replaced with fresh growth media and imaged using fluorescence microscopy to confirm ectopic expression of TDP-43^dNLS^-TagGFP2.

#### Single cell plate-out and expansion

To ensure that the entire population of cells were evenly expressing ectopic TDP-43^dNLS^-TagGFP2 we next performed a dilution cloning process to eliminate any cells which had nuclear TagGFP2 signal. Briefly, the cells were diluted and re-plated into 10x 96-well cell culture plates such that there would be one cell per well of the plate. Wells containing a single cell were noted and eventually expanded once they became confluent. Expanded colonies were imaged for TagGFP2 signal using fluorescence microscopy to confirm that the cells had uniform expression levels of TDP-43^dNLS^-TagGFP2 and that there was no nuclear signal. Once the expected phenotype was confirmed, the top three clonal populations were pooled into a polyclonal cell line and used for future experiments. The cell line is referred to throughout as TDP-43^dNLS^.

### Cellular TDP-43 seeding assays

#### Introduction of TDP-43^LCD^ seeds into TDP-43^dNLS^ cell line

Pre-formed TDP-43^LCD^ seeds were introduced to TDP-43^dNLS^ cells either via addition of seeds directly into the media, or via lipofection (Lipofectamine 3000, ThermoFisher Scientific) as per the manufacturer’s instructions. TDP-43^dNLS^ cells were plated out at 30 % confluency 24 h prior to transfection with 3% (v/v) TDP-43^LCD^ fibrils (WT or variant fibrils), monomer/bovine serum albumin (BSA) or vehicle (Lipofectamine 3000, or buffer only when fibrils were added to cells neat) at equivalent volumes to the fibril test samples. Cells were incubated for a further 24 h after transfection to allow seeding to occur prior to imaging.

#### Equalisation of fibril particles for seeding assays

Where particle equalisation was required, fibril preparations were diluted in fibrillation buffer prior to transfection such that the number of fibril particles added to cells was equal between fibril batch preparations (according to particle concentration quantification (described above)). Fibrils were then added to cells at 3% (v/v) (or diluted further if required).

### Live-cell microscopy

TDP-43^dNLS^ cells were cultured in 96-well plates under the conditions described (+/- TDP-43^LCD^ fibrils or controls) for 24 h after transfection, at which point they were imaged for TagGFP2 fluorescence using a Leica DMi8 inverted microscope with a 20× objective, and FITC excitation and emission (480 nm / 525 nm). Cells were maintained during imaging at 37°C with 5% atmospheric CO_2._

#### Fluorescence recovery after photobleaching (FRAP) of puncta within live TDP-43^dNLS^ cells

Fluorescence recovery after photobleaching (FRAP) experiments were performed using a Leica SP5 confocal microscope and a 63X water immersion objective (HCX PL APO CS 63x 1.2NA) fitted with an incubated chamber box. Cells were maintained during imaging at 37°C with 5% atmospheric CO_2_. TagGFP2 signal was imaged using an argon laser at 488 nm (70% laser power and 6% transmission for imaging, 100% transmission for bleaching). Imaging was performed at a resolution of 128 × 128 pixels with a digital zoom of 5, corresponding to a pixel size of 400 nm. Images were acquired with a scan speed of 700Hz in bidirectional scanning mode with a pinhole of 2 AU, and measurements were made for 90 seconds total. The FRAP time series included ten pre-bleach frames (0.099s/frame), ten bleaching frames (0.08s/frame), ten immediate post-bleach frames (0.099s/frame) followed by 83 subsequent post-bleach frames (1s/frame). Photobleached ROIs were 2.6 µm in diameter. Fluorescence intensities of the photobleached ROI, background ROI and whole cell ROI were imported into the easyFRAP tool for analysis. Data was double normalised and recovery curves were fitted with a double-exponential equation.

### Immunocytochemistry

Cells were pre-fixed by adding an equal volume of 4% (w/v) paraformaldehyde (PFA) (Thermo Fisher Scientific) in 1×PBS to each well. The entire volume of the well was discarded, and cells were washed twice in 1×PBS solution. The cells were then fixed completely by adding 4% (w/v) PFA in 1×PBS and incubating for 15 min at room temperature. The PFA was quenched by washing cells with 0.1 M Tris HCl (pH 8.0) for 10 min with gentle rocking, before permeabilizing the cells via incubation with 0.1% TritonX - 100 in 1×PBS for 10 min at room temperature. Cells were then incubated with blocking buffer (1×PBS, 0.1% TritonX-100, 2% bovine serum albumin (BSA), 10% (v/v) heat-inactivated foetal bovine serum (Bovagen)) for 1 h at room temperature and incubated at 4 °C overnight with gentle rocking in the appropriate primary antibodies diluted in blocking buffer (dilutions as per Table 1). After three 10 min washes in 0.1% TritonX-100/PBS secondary antibodies diluted in blocking buffer were added (dilutions as per Table 1) and incubated for 45 min at room temperature. After three additional washes with 0.1% TritonX-100/PBS, and where nuclear staining was required, Hoescht (ThermoFisher Scientific) was added at a 1:5000 dilution and incubated for 5 min in the dark. Finally, cells were stored in 5% (v/v) PBS or mounting media (depending on the downstream imaging application) at 4 °C.

### Confocal microscopy of fixed cells

Fixed cells were imaged using a Leica Stellaris FALCON confocal microscope using either the 86x (water), 63x (oil immersion), or 10x objectives. To confirm that seeds were present within the cell rather than on top or beneath the cell, z-stacks were obtained using the 86x objective. To do so, we identified a field of view with a small number of cells, defined the ‘top’ of the z-stack as the focal plane wherein the cells were out of focus and the ‘bottom’ as the opposite region wherein the cell was not in focus, and collected images in each emission channel throughout each focal plane throughout the specified depth. To collect colocalisation data, the 63× oil immersion objective was used. TagGFP2 fluorescence was collected using excitation at 470 nm and emission at 520-550 nm. Atto647 fluorescence was collected using excitation at 620 nm and emission at 670 nm. Image acquisition was performed using sequential excitation in order to avoid any bleed-through resulting in false-positive colocalisation values.

### Transmission Electron Microscopy (TEM)

Negative stain TEM samples were prepared by applying 5 µL of fibril samples to 400 mesh carbon coated copper grids (ProSciTech, Queensland, Australia) and incubating on the grid for 30 s. The grids were blotted dry and washed twice with 10 µL filtered water and blotted dry each time before being stained with 2% uranyl acetate for 30 s, blotted dry and allowed to dry for 2 min. Imaging was performed on a T-12 (FEI/Thermo Fisher Scientific) electron microscope.

### Data analysis and Code availability

All scripts and image-processing tools used in this work can be found at https://doi.org/10.5281/zenodo.24296497. A subset of unprocessed data (for each figure) has been provided to examine the analysis workflow used in this work if desired. The data used to produce the final figures and statistics has also been provided and can be found at https://doi.org/10.5281/zenodo.24296497. Brief overarching descriptions of the primary image processing and analysis workflows are described below.

#### Cell segmentation and image processing

Cell segmentation was first performed on fluorescence images containing TagGFP2 signal (TDP-43^dNLS^ cells) using the Cellpose 3.0 (using the ‘cyto2’ model) segmentation algorithm (Stringer et al., 2021). Following segmentation, custom CellProfiler (version 4.2) pipelines were used to correct uneven illumination in raw fluorescence images. The CellProfiler pipeline identified TagGFP2-positive inclusions, related them back to the parental cell mask (obtained via Cellpose), and measured the intensity and size measurements of each cell and inclusion. CellProfiler pipelines used in this work can be found at https://doi.org/10.5281/zenodo.24296497. The data was exported for processing and analysis using custom-written python scripts, briefly described below.

#### Data processing

The percentage of cells with aggregates was calculated by dividing the number of cells that contained at least one (1) aggregate by the total number of cells detected via Cellpose. Where required, normalisation was performed after this point.

To calculate the amount of TDP-43^dNLS^ within aggregates relative to the whole cell (i.e. the proportion of total TDP-43^dNLS^ being sequestered into the aggregate), the integrated intensity of the aggregate was divided by the integrated intensity of the entire cell containing the aggregate. This value was calculated for all cells with aggregates and plotted such that one data point is equal to one cell/aggregate pair.

#### Colocalisation between Atto647-labelled TDP-43 aggregates and TDP-43^dNLS^

To identify colocalisation between Atto647-labelled TDP-43^LCD^ fibrils and TDP-43^dNLS^ inclusions, a CellProfiler pipeline was used (https://doi.org/10.5281/zenodo.24296497). Briefly, this pipeline first identified Hoescht-stained nuclei and the corresponding cell bodies in the emission channel containing TDP-43^dNLS^ signal. Atto647-labelled fibrils and GFP-positive inclusions were identified using fluorescence intensity thresholding in the corresponding emission channels and they were identified as ‘colocalised’ when the identified objects in either channel overlapped by >50%. These relationships were exported from CellProfiler for further processing, plotting and statistical analysis in python scripts.

#### Statistical analysis

All statistical analyses were performed using python code to implement the ‘scipy’ and ‘statannotations’ (Charlier et al., 2023) packages depending on which statistical tests were required. Specific tests used for each set of data can be found in the corresponding figure legends and text.

## Results

### ALS-associated TDP-43^LCD^ point mutations increase in vitro self-seeding but not cross-seeding of TDP-43^LCD^

It has been shown that recombinant and patient-derived TDP-43 assemblies seed the aggregation of endogenous and cytoplasmic TDP-43 in multiple cell models (Kumar et al., 2023; Nonaka et al., 2013; Rummens et al., 2025) and that this impairs TDP-43 function (Scialò et al., 2025), supporting the hypothesis that this process may underlie TDP-43 proteinopathies. However, this mechanism has not been characterised for TDP-43 assemblies which are formed by TDP-43 harbouring ALS-associated point mutations. Therefore, we set out to determine whether variants of TDP-43^LCD^ (G335D, A382P, and W385G) form amyloid fibrils that are comparable to wild-type TDP-43^LCD^ fibrils (WT), and whether these fibrils are more susceptible to seeding further TDP-43^LCD^ aggregation.

We first assessed the capacity of each of the TDP-43^LCD^ variants to form fibrils using standard fragmentation-based kinetic fibril formation assays by incubating recombinantly purified monomer of each variant at 37 °C with shaking and measuring the change in Thioflavin-T (ThT) fluorescence over time. For all variants, when incubated alone, an increase in ThT fluorescence over time was observed, exhibiting aggregation kinetics typical of amyloid fibril formation (i.e., lag-phase, exponential growth/elongation phase, plateau) (Wetzel, 2006) **(Fig. 1A-i, B-i, Supp Fig. 1A)**. We fit the ThT curves with a Boltzmann sigmoid function to derive these fibril formation parameters **(Supp Fig. 1A)**. Kaplan-Meier analysis of the lag-phase (Abdolvahabi et al., 2017; Walker et al., 2026) **(Fig. 1 B-ii)** from thirty wells of each variant showed that the lag-phase of monomeric A382P and W385G did not significantly differ (at 3.8 and 3.9 h respectively), however, both variants had significantly shorter lag-phases and more rapid fibril elongation than WT (5.0 h) (p < 0.01) and G335D (6.3 h) (p < 0.01) **(Fig. 1B-i-ii)**. Additionally, despite the initial and median nucleation times differing substantially between variants (exception to A382P and W385G), once nucleation began all replicates of each variant were highly coordinated. This is evidenced by >80% of replicates nucleating within 20 minutes of the first nucleation event for that variant. This suggests that the variants are altering the barrier to nucleation, but the nucleation events are highly similar in how they occur at the molecular level.

**Figure 1.**
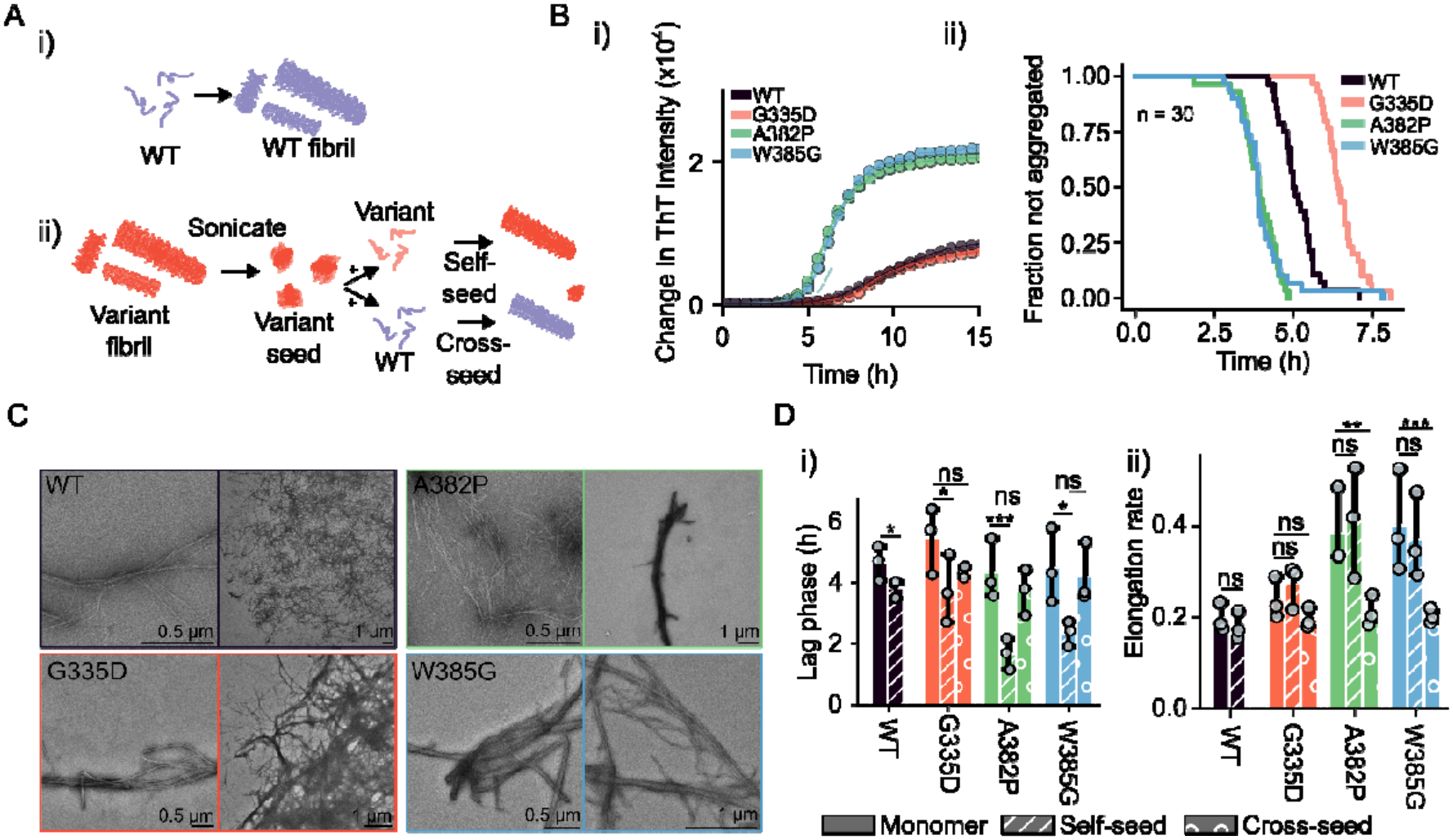
Wild-type and ALS-associated variants of TDP-43^LCD^ amyloid fibrils self-seed but do not cross-seed aggregation. **(A)** Schematic representation of i) amyloid fibril formation of TDP-43^LCD^ and ii) seeded fibril formation. **(B) (i)** Representative ThT curves showing the change in ThT fluorescence over time for all variants of TDP-43^LCD^ without seed. Shaded regions show the standard error for three technical replicates. Curves were fit to a Boltzmann sigmoid model from which lag-phase duration (h) was derived and subsequently analysed in panels B-ii and D. **(ii)** Kaplan Meier survival curves showing for each variant the length of the lag-phase (h) from thirty individual wells (technical replicates) within a single biological ThT assay replicate. **(C)** Electron micrographs of each of the TDP-43^LCD^ variant fibrils formed in the absence of ThT, harvested after 20 h incubation. Scale bars are variable and indicated in each image (µm). **(D)** The average (+/- S.E.M) length of the **(i)** lag-phase (h) and **(ii)** elongation rate (ΔThT/h) for each TDP-43^LCD^ variant when pre-formed, fragmented fibrils (3 % v/v) were incubated with monomer of the same variant (‘Self-seed’, hashed bars), TDP-43^LCD^ WT monomer (‘Cross-seed’, circles in bars), or with monomer of that variant in the absence of any fibrils (‘Monomer’, flat) across three biological replicates. Statistical significance was assessed by one-way ANOVA with Tukey’s multiple-comparisons test ( \**p* < 0.05, \*\**p* < 0.01, \*\*\**p* < 0.001).

Transmission electron microscopy (TEM) from a subset of samples at fibrillation endpoint confirmed the presence of amyloid fibrils for all TDP-43^LCD^ variants **(Fig. 1C)**. However, these were often found in large tangles, with many individual fibrils sticking together. Heterogeneous fibril morphologies have previously been reported for TDP-43 WT (full length) (Cao et al., 2019). However, the clumped and heterogeneous nature of the fibril preparations analysed here prevented us from conclusively determining whether morphological differences existed between variants.

Now that we had confirmed the presence of amyloid fibrils in all samples, we sought to test whether fragmented fibrils formed by each variant would self-seed their own monomers and cross-seed TDP-43^LCD^ WT monomers *in vitro*. To do so, we fragmented end-point fibrils of each variant via sonication (Kozell et al., 2024) and mixed the resulting seeds (3 % v/v) with monomers of either the same TDP-43^LCD^ variant (self-seeding) or WT (cross-seeding) **(Fig. 1A-ii)**. The mixtures were monitored for change in ThT signal over time as described above. We observed a significant decrease in the lag-phase compared to monomer alone for all variants, indicating that fibril elongation began earlier due to self-seeding **(Fig. 1D-ii, Supp Fig. 1B)**. Importantly, the ThT signal of the seeds when they were incubated in the absence of any monomeric TDP-43 did not change over the course of the incubation **(Supp Fig. 1B)**. Meanwhile, the elongation rate in self-seeded samples was not impacted by seeding for any variant, suggesting that once nucleation has occurred, the kinetics of fibril elongation are similar to fibril formation from monomer alone **(Fig. 1D-ii)**. Surprisingly, this was not the case when the variants were cross-seeded with WT seeds, where we observed the lag-phase of cross-seeded samples matched unseeded samples **(Fig. 1D-i, Supp Fig. 1B)**. Moreover, the elongation rate during cross-seeding was similar to TDP-43^LCD^ WT monomer incubation alone **(Fig. 1D-ii)**. Together, this suggests that the variant TDP-43^LCD^ oligomers do not measurably accelerate the templating of monomeric TDP-43^LCD^ WT but do seed rapid fibril formation in the presence of the same monomeric species.

### Wild-type and variant TDP-43^LCD^ amyloid fibrils seed endogenous and ectopic TDP-43 in living cells

Next, we wanted to determine whether recombinant TDP-43^LCD^ WT and variant fibrils could be taken up by cells and subsequently seed the aggregation of soluble ectopic TDP-43 within the cells. To do so, we developed a HEK-293T cell model stably expressing cytoplasmic TDP-43 (i.e., TDP-43 with a defective nuclear localisation sequence, dNLS) conjugated to TagGFP2 (referred to throughout as TDP-43^dNLS^ cells). TDP-43 knock-out or aggregation in HEK-293T cells has not been reported to be lethal, making this cell line advantageous for examining seeding without confounding processes like cell death.

To this end, we formed recombinant TDP-43^LCD^ fibrils as above, sonicated them to produce seeds, and added them neat or used Lipofectamine-based transfection to deliver them into cells. After 24 h, the cells were imaged using fluorescence microscopy to identify GFP puncta which were used as an indicator of TDP-43 seeding **(Fig. 2A)**. Puncta formation only occurred in cells that were transfected with TDP-43^LCD^ seeds, whereas all controls (untreated, TDP-43^LCD^ monomer, bovine serum albumin [BSA], seeds without transfection) showed minimal puncta **(Fig. 2B and C)**. Immunostaining for the His-tag on the TDP-43^LCD^ seeds confirmed TDP-43^LCD^ seeds were internalised and colocalised with GFP puncta **(Fig. 2D)**. Meanwhile, fluorescence recovery after photo bleaching (FRAP) of GFP puncta in seeded cells determined the molecules within the puncta were highly immobile **(Supp Fig. 2)**. The requirement of transfection to observe seeding is likely due to HEK-293T cells having minimal levels of micropinocytosis (Canton et al., 2016), which is a caveat to this model of prion-like aggregation.

**Figure 2.**
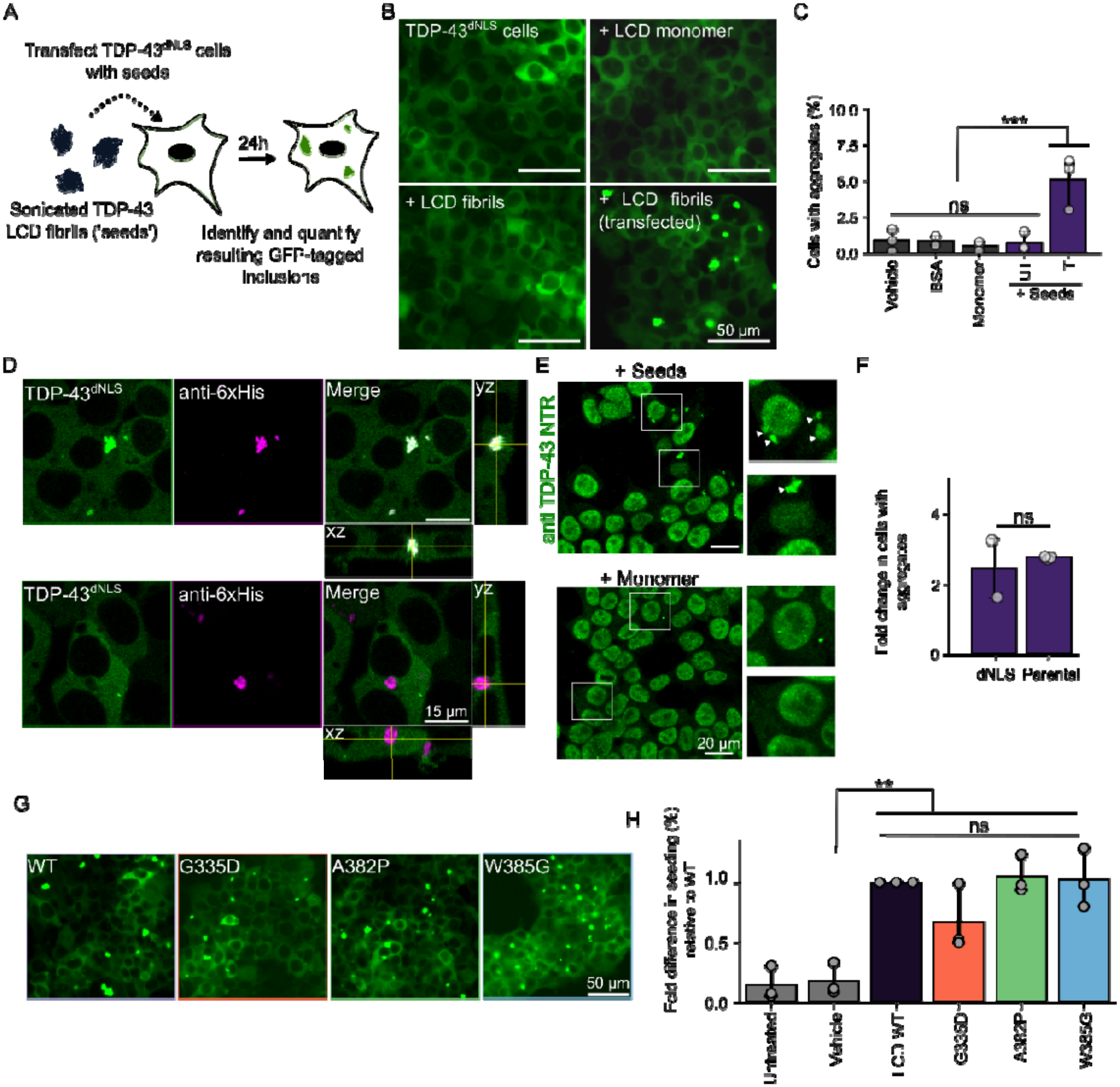
Pre-formed TDP-43^LCD^ amyloid fibrils seed the aggregation of endogenous and ectopic TDP-43 when transfected into a HEK293T cell model. **(A)** Schematic depiction of cellular seeding model. **(B)** Representative fluorescence images of TDP-43^dNLS^ stable cells showing transfected fibrils seed aggregation. Scale bar = 50 µm. **(C)** The percentage of cells that contained TDP-43^dNLS^ puncta (+/-S.E.M). A one-way ANOVA with Tukey’s post-hoc test was used to analyse the difference between treatments. \*\*\**p* < 0.001, ns = no significance. **(D)** Representative z-stacks of TDP-43^dNLS^ cells transfected with recombinant TDP-43^LCD^ WT seeds prior to being fixed and immuno-stained for the 6×His-tag. Green = TDP-43^dNLS^, magenta = anti-6×His; orthogonal views along the xz- and yz-axis of the stack are shown for each image. Scale bar = 15 µm. **(E)** Parental HEK293T cells transfected with TDP-43^LCD^ WT (monomer or seed), and immuno-stained for N-terminal TDP-43. Scale bar = 20 µm. Boxes highlight regions shown in close-up (right); arrows highlight TDP-43 inclusions. **(F)** Fold-change (+/- S.E.M) in the percentage of aggregate-positive TDP-43^dNLS^ or parental HEK293T cells 24 h after transfection with TDP-43^LCD^ WT seeds. Aggregates were identified by TDP-43^dNLS^-TagGFP2 in the TDP-43^dNLS^ cell line and by N-terminal TDP-43 immunostaining in parental cells. Values were normalized to the corresponding monomeric TDP-43^LCD^ WT control from the same replicate. **(G)** Representative fluorescence images showing TDP-43^dNLS^ cells transfected with TDP-43^LCD^ seeds (WT, G335D, A382P, or W385G). Scale bar = 50 µm. **(H)** TDP-43^dNLS^ inclusions were identified in untreated cells, after cells were transfected with TDP-43^LCD^ seeds (WT, G335D, A382P, or W385G), or when treated with vehicle controls. The fold-change (relative to TDP-43^LCD^ WT) in the percentage of cells positive for TDP-43^dNLS^ inclusions is shown for three independent replicates (+/-S.E.M). A one-way ANOVA with Tukey’s post-hoc test was used to analyse the difference between treatments. \*\**p* < 0.01, ns = no significance.

We then sought to establish whether internalisation of TDP-43^LCD^ seeds by the parental HEK-293T cells leads to the templated aggregation of endogenous TDP-43 in the same manner as observed for TDP-43^dNLS^. To do so, we transfected both the parental HEK293T and TDP-43^dNLS^ cell lines with either TDP-43^LCD^ monomer or pre-formed TDP-43^LCD^ seeds and used immunocytochemistry to probe for TDP-43 aggregates with an antibody specifically raised against the N-terminal region of TDP-43 **(Fig. 2E)**. We observed that the parental cells also formed cytoplasmic TDP-43 puncta when transfected with TDP-43^LCD^ seeds, but not monomeric protein **(Fig. 2E)**. Moreover, the increase in the percentage of aggregate-positive cells upon transfection with seeds, compared to monomeric TDP-43^LCD^, was comparable between the two cell lines **(Fig. 2F, Supp Fig. 3)**. This indicates that internalisation of exogenous TDP-43^LCD^ seeds templates the aggregation of endogenous TDP-43 as well as TDP-43^dNLS^.

**Figure 3.**
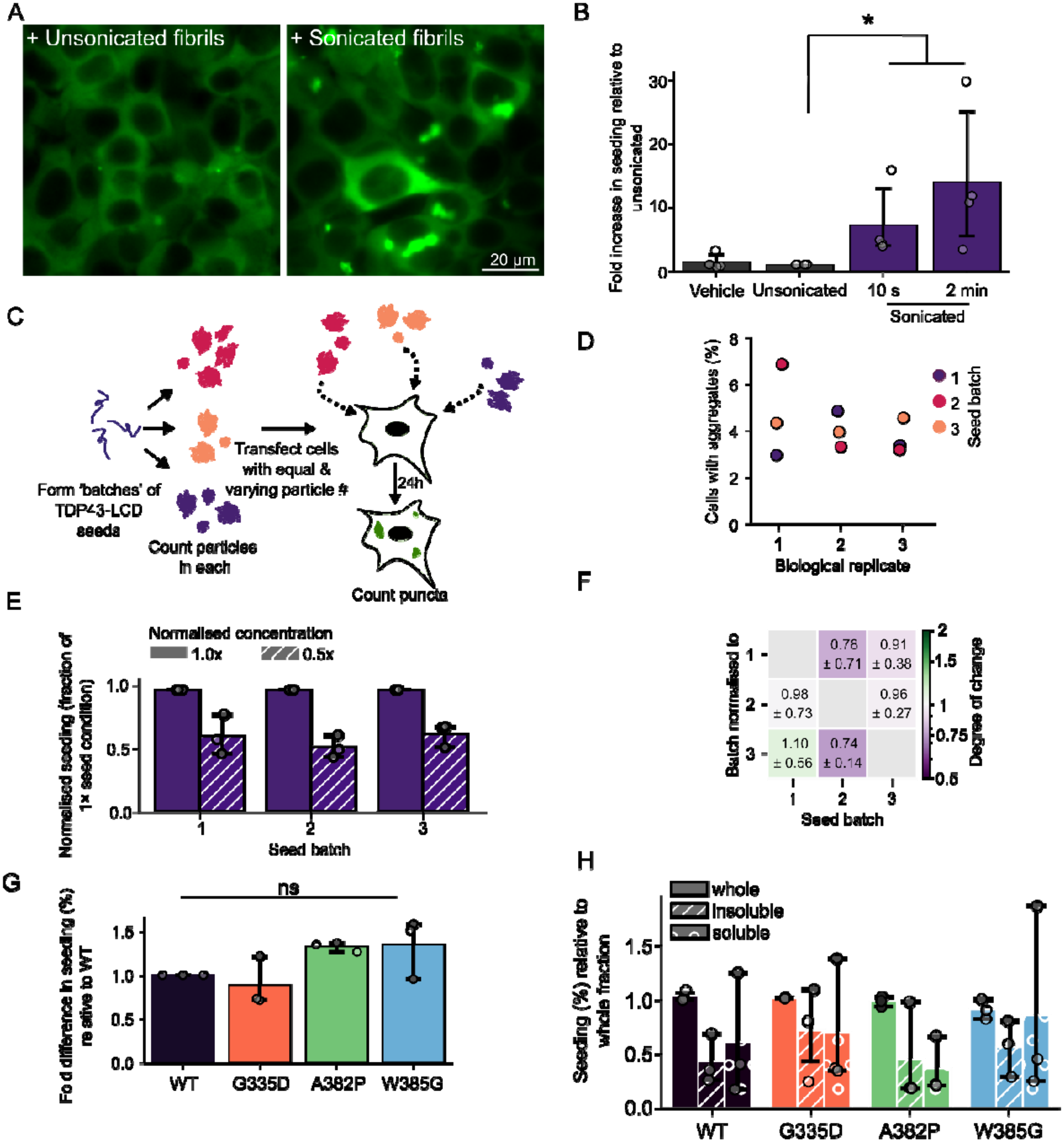
Cellular seeding is determined by multiple seeding competent species within a population. **(A)** HEK-293T cells expressing TDP-43^dNLS^-TagGFP2 were transfected with TDP-43^LCD^ WT fibrils sonicated for 2 min or left unsonicated. Inclusions appear as bright GFP puncta. **(B)** Percentage of cells with inclusions after treatment with vehicle, unsonicated fibrils, or fibrils sonicated for the indicated times. Values are expressed relative to the unsonicated sample from the same biological replicate. **(C)** Workflow for panels D–G: fibrils formed on separate days (batches) were sonicated to generate seeds, particles were counted to determine concentration, and cells were transfected at equal or varying particle amounts to assess seeding efficiency. **(D)** Seeding (% of cells with puncta) of separately generated TDP-43^LCD^ WT fibril batches, across three biological replicates. **(E)** Seeding at equal (1.0×) and half (0.5×) monomeric concentrations for each batch, expressed as percentage of cells positive for inclusions relative to the 1.0× concentration. **(F)** Comparison of seeding between fibril batches following particle concentration equalisation. Each row represents the reference batch to which the particle concentrations were normalised, and each column represents the batch used for transfection. Values indicate seeding relative to the reference batch, with the mean +/- S.D. calculated across three independent biological replicates. **(G)** Particle concentrations of TDP-43^LCD^ WT and variant (G335D, A382P, W385G) were measured and equalised to WT prior to transfection. Data show percentage of cells with aggregates relative to WT. **(H)** Cells were transfected with whole (unfractionated), insoluble (pellet), or soluble (supernatant) fractions of WT or variant fibrils. Percentages are relative to the unfractionated sample. Error bars shown are +/-S.E.M. Data in (B) and (G) were analysed by one-way ANOVA with Tukey’s post hoc test; ns, p > 0.05; *p < 0.05.

Finally, we wanted to determine whether our TDP-43 variants (G335D, A382P and W385G), that did not cross-seed aggregation of TDP-43^LCD^ WT *in vitro*, could seed TDP-43^dNLS^ (WT) *in cyto*. To this end, we transfected seeds of each of the TDP-43^LCD^ variants into the TDP-43^dNLS^ cell line and again imaged for the presence of GFP puncta. Unlike our *in vitro* cross-seeding assay, the TDP-43^LCD^ variants did seed the aggregation of WT TDP-43^dNLS^ in living cells **(Fig. 2G)**, as determined by the formation of GFP puncta. We found that whilst all variants seeded the aggregation of TDP-43 significantly more than treatment with vehicle alone, the variant seeds did not significantly alter the amount of cytoplasmic TDP-43 aggregation relative to WT seeds **(Fig. 2H)**. This suggests that TDP-43 cross-seeding can occur in cells and is not sensitive to the underlying TDP-43 variant. These findings contrast with our *in vitro* assays, in which the variant seeds did not reduce the lag-phase of TDP-43^LCD^ WT monomer aggregation, indicating that lag-phase duration may not fully capture cross-seeding interactions between TDP-43 variants.

### Fibril batch, size and particle number influence TDP-43^dNLS^ seeding in cells

Although TDP-43^LCD^ variants did not alter the amount of seeding that occurred in our cell seeding model **(Fig. 2)**, it is possible that particle concentration, rather than protein concentration, influences the degree of observed seeding (Miller et al., 2024; Ohira et al., 2025; Xue et al., 2010, 2008). To our knowledge there have been no previous efforts to quantify the particle concentration of TDP-43 seed samples prior to their use in cellular seeding assays; rather, most work reports fibril concentration as the measured monomer concentration prior to aggregation (Kumar et al., 2023; Rummens et al., 2025; Scialò et al., 2025), making comparison across reports difficult. We therefore investigated whether particle size and particle concentration impacts the cellular seeding propensity of TDP-43^LCD^ WT and variant seeds.

To do so, we first transfected the TDP-43^dNLS^ cell line with equal monomer concentrations (600 nM) of TDP-43^LCD^ WT seeds that were sonicated for varying lengths of time or not sonicated at all. We first confirmed that sonication broke the TDP-43^LCD^ WT assemblies apart **(Supp Fig. 4)**. We observed that whilst puncta did form in the presence of unsonicated fibrils, the percentage of cells that contained aggregates was similar to vehicle alone **(Fig. 3A, B)**. In contrast, treating the cells with sonicated fibrils resulted in a significant increase in puncta-positive cells **(Fig. 3A, B)** although seeding varied substantially between replicates. To test whether the variability was due to differences in the seeding propensity between independently prepared fibril batches, we formed several new batches of TDP-43^LCD^ WT fibrils in an identical manner and treated the cells with them **(Fig. 3C, D).** Indeed, seeding again varied substantially between fibril batches and biological replicates **(Fig. 3D)**. To determine whether particle concentration contributed to this variability, cells were treated by half the usual amount of fibrils (300 nM monomer concentration) and we observed approximately proportional reductions in seeding within each of the same batch of fibrils **(Fig. 3E)**. We also determined the ratio of puncta intensity:diffuse TDP-43^dNLS^ intensity, as this metric reports the amount of TDP-43^dNLS^ being sequestered into aggregates. When compared across different seed batches, the proportion of TDP-43^dNLS^-TagGFP2 that was sequestered into aggregates did not change as a result of particle dilution or batch **(Supp Fig. 5)**. These data indicate that reducing the amount of fibril material reduces cellular seeding, consistent with a concentration-dependent relationship.

**Figure 4.**
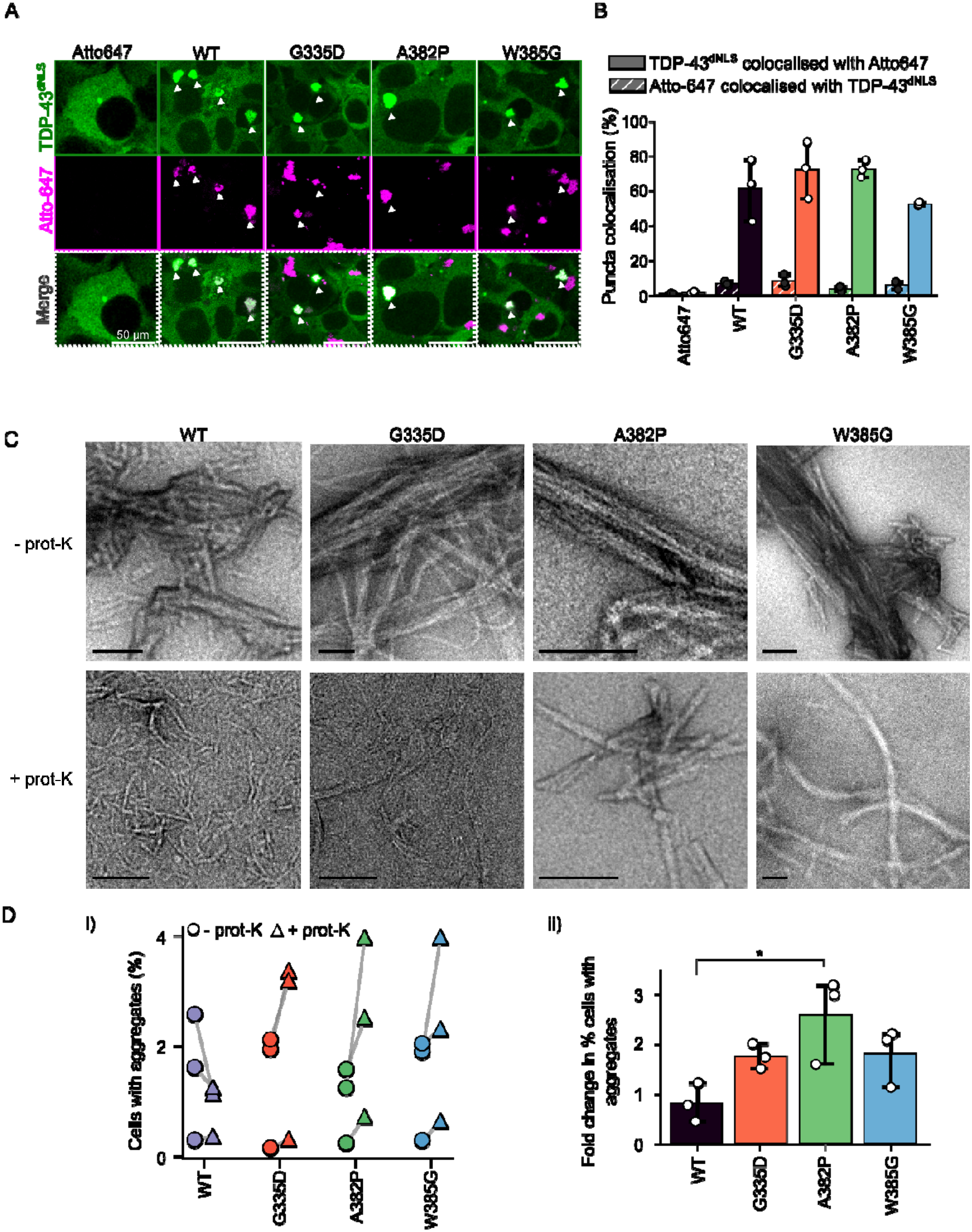
A small proportion of TDP-43^LCD^ fibrils are seeding-competent, and partial protease digestion increases the seeding capacity of fibrils. TDP-43^LCD^ fibrils (WT, G335D, A382P and W385G) were non-specifically labelled using NHS-Atto647 fluorophore. TDP-43^dNLS^ cells were treated with fibrils and imaged after 24 h incubation using confocal microscopy. **(A)** Representative confocal images of TDP-43^dNLS^ cells transfected with Atto647-labelled fibrils or dye alone. Images show TDP-43^dNLS^ (green) and Atto647-labelled fibrils (magenta), and colocalisation in the merged images. Scale bars = 50 µm. **(B)** Quantification of colocalisation between TDP-43^dNLS^ inclusions and Atto647-labelled fibril particles (mean +/-S.E.M), expressed as the percentage of inclusions that are colocalised with a particle in the opposing emission channel. **(C)** Representative TEM micrographs of untreated and proteinase-K-treated TDP-43^LCD^ fibrils for each variant. Scale bars = 100 nm. **(D)** Seeding activity of untreated and proteinase-K-digested fibrils in TDP-43^dNLS^ cells. i) Paired analysis showing the percentage of TDP-43^dNLS^ cells containing aggregates following treatment with undigested (circles, ‘- prot-k’) or digested (triangles, ‘+ prot-k) fibrils. Data from each paired replicate are connected via grey lines. ii) Fold-change in the percentage of aggregate-positive cells as a result of fibril digestion calculated from paired replicates shown in (D-i). Data represent three (3) biological replicates. Statistical significance was assessed using one-way ANOVA with Tukey’s post-hoc test; * p < 0.05.

Taking this into account, we next quantified the number of fibril particles present in each batch via multi-angle dynamic light scattering (Austin et al., 2020) and nanoparticle tracking (Filipe et al., 2010). However, both techniques were inadequate due to the high heterogeneity in size range (Austin et al., 2020; Filipe et al., 2010). We instead counted particles in each fibril batch by diluting them into buffer containing ThT and drying out a small volume on a slide so that the ThT-positive puncta could be counted **(Supp Fig. 6)**. We then diluted a subset of each of the three batches so that they had the same particle concentration, and transfected TDP-43^dNLS^ cells at the original particle concentration and an equalised particle concentration **(Fig. 3C)**, reasoning that equalising particle concentrations between samples would lead to equivalent seeding. As expected, the seeding propensity between batches prior to altering the particle concentration was highly variable between biological replicates and fibril batches **(Supp Fig. 7A)**. Interestingly, however, equalising the number of particles between batches did not result in a reduction in variability, or equalisation of the seeding propensity between all three batches **(Fig. 3F; Supp Fig. 7A, B)**. Additionally, when we altered the particle concentration of the TDP-43^LCD^ variant seeds to be equal to the WT seeds prior to treating the TDP-43^dNLS^ cells, the amount of seeding that occurred in the presence of the variant seeds was not significantly different to WT seeds **(Fig. 3G)**. Together, these findings demonstrate that although fibril abundance contributes to cellular seeding efficiency, visible fibril particle concentration alone does not explain the variability observed between independently prepared seed batches.

To determine whether the variability in seeding may be due to the presence of small, soluble oligomers that were not detected during particle quantification, we crudely fractionated the variant TDP-43^LCD^ fibril samples via centrifugation and seeded the TDP-43^dNLS^ cells with the unfractionated (whole), soluble (supernatant) and insoluble (resuspended pelleted material) fractions. Notably, there were no, or very few, visible particles in the soluble fraction using our particle quantification method **(Supp Fig. 8i)**, however there was a small amount of TDP-43 present in these fractions detectable via immunoblot **(Supp Fig. 8ii)**. We found that for all variants, both the soluble and insoluble fractions triggered aggregation in the cells, with the soluble fraction contributing up to 50% of the whole fraction **(Fig. 3H)**. However, the extent that each fraction contributed to the total seeding propensity was highly variable. This indicates that soluble nanoscopic species contribute to the overall seeding propensity of the fibril batches. Importantly, this is not due to the presence of additional monomeric TDP-43 in the soluble fraction, as we showed previously that aggregation does not occur in these cells as a result of transfection with monomer or buffer alone **(Fig. 2)**. Together, these findings indicate that TDP-43 fibril batches comprise multiple seeding-competent populations whose relative abundance varies between preparations, thereby contributing to variability in cellular seeding.

### A subset of TDP-43^LCD^ fibrils seed TDP-43^dNLS^ and seeding is enhanced by partial digestion of ALS-associated variant fibrils

Because we had identified that TDP-43^dNLS^ seeding was highly variable, and the seeds themselves had considerable heterogeneity regarding size and particle count, we next interrogated whether particle sub-populations may be more seeding-competent. We hypothesised that these may vary between batch and variant due to potential structural polymorphisms. We fluorescently labelled the variant seeds with an NHS-Atto647 fluorophore and treated our TDP-43^dNLS^ cell line with them, or Atto647 alone. We imaged the cells to quantify colocalisation between Atto647-positive particles (recombinant fibrils or dye alone) and the TDP-43^dNLS^ puncta. Although a small number of visible dye particles were detected when Atto647 alone was transfected into the cells, they were not colocalised with any of the TDP-43^dNLS^ aggregates, confirming that they are not likely to be caused by fluorophore internalisation **(Fig. 4A, B, Supp Fig. 9)**. Importantly, very few TDP-43^dNLS^ puncta were observed in this treatment. In contrast, treating the cells with labelled TDP-43^LCD^ WT and variant fibrils caused TDP-43^dNLS^ aggregates to form **(Fig. 4A, Supp Fig. 9).** For all variants, 60-80% of these puncta were colocalised with Atto647-labelled seeds, suggesting that TDP-43^dNLS^ puncta formed by templating off the internalised seeds **(Fig. 4A, B)**. However, for all TDP-43^LCD^ variants, most of the labelled seeds **(> 90%, Fig. 4A, B)** did not colocalise with any TDP-43^dNLS^ puncta. This suggests that only a small proportion (< 10%) of the visible seeds that enter the cells are seeding-competent in our model. As reported for our other assays, there was no significant difference in the proportion of seeding-competent fibril particles between variants.

Given that we **(Fig. 1)** and others (Lin and Dickson, 2008; Mompeán et al., 2015; Rummens et al., 2025; Scialò et al., 2025) have shown that TDP-43^LCD^ fibrils laterally associate to form tangles of fibrils, we propose that the ‘seeding-competent’ particles could be those which have a greater degree of exposed fibril surface available for TDP-43^dNLS^ monomer to template from. To test this, we incubated the fibrils with proteinase-K to partially digest tangled fibrils and leave only the fibril ‘core’ (Kumar et al., 2023). After incubation with the protease, we separated the digested, soluble material via centrifugation and the remaining pelleted fibrils were resuspended for TEM to compare fibril particle morphology and distribution **(Fig. 4C, Supp Fig. 10)** and transfection into our TDP-43^dNLS^ cell seeding model to compare the seeding propensity of undigested vs. digested fibrils **(Fig. 4Di-ii)**. As expected, TEM confirmed that for all variants, digestion of the fibrils reduced the number of large, tangled, clumps of protein (**Fig. 4C, Supp Fig. 10)**. Moreover, the fibrils that were digested appeared to have smoother surfaces, although a range of fibril sizes and morphologies remained.

Interestingly, digestion of the variant TDP-43^LCD^ fibrils but not WT tended to increase the proportion of aggregate-positive cells relative to their undigested counterparts **(Fig. 4D-i)**. Although this trend was observed consistently across biological replicates, substantial variability in the percentage of cells with aggregates between fibril preparations meant that the effect did not reach statistical significance. Comparison of the digestion-induced fold change in aggregate formation revealed an approximately 2-3-fold increase in seeding across all variants **(Fig. 4D-ii)**, with only the A382P variant exhibiting a significantly greater increase than WT. Together, these findings suggest that ALS-associated mutations may alter the properties of the protease-resistant fibril core. If similar proteolytic digestion occurs *in vivo*, exposure of these fibril cores may influence the seeding capacity of the TDP-43 aggregates that form.

## Discussion

There is increasing evidence that TDP-43 aggregates can seed monomeric TDP-43 and that prion-like spread of these species may contribute to ALS pathology. Here, we examined how ALS-associated mutations in the TDP-43 LCD influence prion-like seeding, and how fibril concentration and heterogeneity may modulate this process. We show that, *in vitro*, ALS-associated variant fibrils self-seed more efficiently compared to cross-seeding WT monomer. We further demonstrate that both WT and variant TDP-43^LCD^ fibrils are taken up by cells and can seed wild-type TDP-43^dNLS^ and endogenous TDP-43, although only a subset of internalised fibrils are seeding-competent. Finally, our data indicate that exposure of the fibril core enhances the seeding propensity of variant TDP-43 fibrils in cells, supporting previous findings (Kumar et al., 2023).

Most studies that seed TDP-43 aggregation in cells using recombinant protein use different methods to generate seeds and typically report only monomer-equivalent concentrations, with limited characterisation of seed size, particle number, or structural heterogeneity. There is also a lack of investigation into how these properties link to downstream seeding effects in cells with important implications for modelling this facet of TDP-43-associated disease. Here, we directly assessed the impact of particle concentration and size by varying sonication conditions and show that smaller, more abundant fibril particles exhibit greater seeding efficiency in cells. In doing so, we highlight the importance of particle characteristics (including but not limited to size, solubility, and exposure of fibril surfaces) rather than monomer concentration alone, when interpreting cell-based amyloid seeding assays. As expected, we observed variability in seeding propensity between fibril batches. However, equalising the particle concentration between batches did not result in similar seeding efficiency or reduce variability, suggesting that other factors in addition to particle number influence the seeding outcome. One explanation is intrinsic heterogeneity in the fibril properties (such as size distribution (Lin and Dickson, 2008) or structural polymorphism (Cao et al., 2019; Close et al., 2018; Klement et al., 2007; Kollmer et al., 2019; Sharma et al., 2024; Yang et al., 2022)) that persists despite particle equalisation, resulting in differing proportions of highly seeding-competent species between batches. Alternatively, limitations in the particle quantification techniques used in this work may underestimate smaller or sub-diffraction species, which we show can seed aggregation despite being undetectable by light microscopy **(Fig. 3H)**. Addressing these challenges is technically non-trivial, as seeds must be quantified immediately prior to cellular exposure, limiting the feasibility of time-intensive structural approaches (such as EM or cryo-EM). Nevertheless, future studies could combine size-based fractionation with single-particle (Filipe et al., 2010) or super-resolution imaging methods (Turner et al., 2025) to better resolve fibril subpopulations and relate their structural (Aubrey et al., 2025; Zhu et al., 2014) and surface properties (Bongiovanni et al., 2016) to seeding behaviour. Such approaches would provide critical insight into how fibril heterogeneity and mutation-driven changes in fibril architecture contribute to prion-like TDP-43 pathology.

Using *in vitro* ThT assays, we show that pre-formed fibrils self-seed WT and variant TDP-43, with the most pronounced effect observed for the ALS-associated A382P variant. Although substitutions at this position have previously been linked to ALS (Camdessanché et al., 2011; Daoud et al., 2009; Pesiridis et al., 2009) the enhanced seeding observed for A382P was unexpected, given that proline residues are often considered disruptive to amyloid structure (Lin et al., 2023; Sun et al., 2014). However, we consistently observed the formation of mature, stable amyloid fibrils via EM (**Fig. 1C**), even following proteolytic digestion (**Fig. 4**) suggesting that this mutation may promote the formation of highly seeding-competent polymorphic fibril species. Strikingly, we found that cross-seeding variant fibrils with wild-type TDP-43 monomer substantially reduced the seeding effect, resulting in aggregation kinetics comparable to monomer alone. This indicates that variant TDP-43^LCD^ seeds do not efficiently template aggregation of wild-type monomer in these conditions, and that rapid seeding is favoured by sequence-matched oligomer-monomer interactions. Such specificity may reflect differences in oligomer surface chemistry or structural organisation, requiring significant conformational rearrangement for heterologous monomers to adopt a compatible amyloid-precursor state.

Although we did not detect clear morphological differences between variant fibrils formed by negative-stain EM, higher-resolution approaches such as cryo-EM or NMR may reveal distinct structural polymorphs or subpopulations underlying the differences in seeding between them. Importantly, the lack of efficient cross-seeding contrasts with reports for other amyloidogenic proteins, including Aβ and α-synuclein, which have been shown to cross-template aggregation between amyloid-forming proteins (Subedi et al., 2022), suggesting a potentially greater degree of sequence or structural specificity in TDP-43 prion-like seeding.

We found that TDP-43 fibrils seed aggregation of both ectopic and endogenous TDP-43 following uptake by our cell model. This is consistent with previous reports (Scialò et al., 2025) and supports a role for intracellular seeding in the propagation of TDP-43 pathology in ALS. Notably, we observed no difference in seeding efficiency between wild-type and variant fibrils in cells, despite the enhanced self-seeding capacity of variant fibrils compared to WT *in vitro*. This suggests that, in this cellular context, mutation-associated pathogenicity is unlikely to be driven primarily by enhanced prion-like seeding. Although fibril uptake in this system relied on transfection reagents, similar intracellular seeding has been reported in more physiologically relevant models, including iPSC-derived neurons (Rummens et al., 2025).

For all mutations, the majority of cytoplasmic TDP-43 aggregates formed in cells were colocalised with a fluorescently labelled seed, indicating that aggregation predominantly occurred via direct templating from a fibril surface rather than as a non-specific cellular response. We did not observe complete colocalisation, which may reflect the presence of unlabelled, or nanoscopic fibril species, or a small degree of seed-independent aggregation. Consistent with this, we found that the soluble fraction of recombinantly formed fibril preparations, which likely contains small oligomeric species, was capable of seeding aggregation in cells **(Fig. 3)**. Small, soluble amyloid oligomers have been shown to be highly aggregation-prone (Ohira et al., 2025) and thus future work should confirm the presence of and aggregation propensity of these species.

Conversely, when examined from the perspective of the seeds themselves, only a small subset (<10%) of labelled fibrils that entered cells colocalised with newly formed TDP-43 aggregates. This imbalance indicates that while aggregation is largely seed-dependent, the majority of internalised fibrils are not seeding-competent. Notably, this proportion was similar across all variants tested, suggesting that limited seeding competence is a general property of TDP-43 amyloid fibrils rather than a mutation-specific effect. Given the well-documented heterogeneity of amyloid fibrils and the existence of multiple TDP-43 fibril polymorphs resolved by cryo-EM (Li et al., 2021; Sharma et al., 2024), it is possible that only specific structural subpopulations possess high seeding activity. While polymorph-dependent seeding has been demonstrated for other amyloidogenic proteins, including α-synuclein and Aβ (Cruceta et al., 2023; Tittelmeier et al., 2022), this has not yet been directly established for TDP-43.

The observation that only a small subset of internalised fibrils were seeding-competent suggests that intrinsic properties of the fibrils, rather than uptake alone, determine their ability to template aggregation in cells. Our TEM showed that TDP-43 fibrils readily self-associate into large tangles of fibrils; these associations persist, at least in part, following sonication. Such association is likely to limit the accessibility of fibril surfaces from which monomers may template, as hydrophobic surface regions are likely to be those buried within fibril clusters (Li et al., 2021). In support of this model, partial proteolytic digestion of fibrils resulted in increased fibril dispersion and enhanced seeding activity, most notably for the A382P variant (**Fig. 4**). Together, these data suggest that exposure of otherwise occluded fibril surfaces, rather than particle number alone, is a key determinant of cellular seeding efficiency.

Furthermore, these data have important implications for future therapeutic investigations for ALS and amyloidogenic diseases generally. Firstly, we show that modelling in-cell amyloid seeding using recombinant protein is highly variable at least for TDP-43, which makes searching for therapies that can ablate prion-like propagation difficult. Work should be done to create a standardised and reproducible system of seeding, potentially by using patient-derived material to create and distribute well-defined seeds to the research community. Secondly, there is a move towards therapies that degrade TDP-43 via the lysosome, which may not be a good strategy given proteolytic digestion enhances TDP-43 seeding. Previous studies have shown that specific amyloid-β polymorphs (Lambeth and Julian, 2021), as well as α-synuclein, tau and TDP-43 (McGlinchey et al., 2017; Sampognaro et al., 2023) fibrils harbouring disease-associated point mutations, exhibit increased resistance to lysosomal protease activity. Similarly, the fibril core of TDP-43 (Kumar et al., 2023) and MAPT/tau (Sharma et al., 2024) revealed by protease digestion increased seeding-competency in cells compared to laterally associated, undigested fibrils. Indeed, many therapies in development have not been examined in seeding models as a benchmark, leaving questions as to their true effectiveness in patients. We propose that therapies for proteinopathies, where seeding is a suspected component of disease, should be tested in seeding models.

In conclusion, our work supports previous findings that TDP-43 can act in a prion-like manner and that this is substantially enhanced via proteolytic digestion with important implications for therapy. Furthermore, we show that whilst *in vitro* variant-WT cross-seeding is not apparent, self-seeding occurs readily in purified systems. This is not mirrored in cells however, where WT, G355D, A382P, and W385G all seeded endogenous and transfected TDP-43. In future, more TDP-43 variants should be explored and the fibril formation assays standardised across the field to generate more meaningful and reproducible data regarding TDP-43 seeding in therapeutic and basic discovery.

## Author contributions

**Lauren J. Rice:** investigation; methodology; analysis; writing – original draft; writing – review and editing. **Thomas B. Walker:** investigation; methodology; writing – review and editing. **Siobhan C. Suters:** investigation; methodology; writing – review and editing. **Sienna Casolin**: investigation; methodology; analysis; writing – review and editing. **Luke McAlary:** conceptualisation; supervision; writing – review and editing; project administration; funding acquisition.

## Acknowledgements

Luke McAlary acknowledges funding from Motor Neuron Disease Australia (MNDA), FightMND (IM-126), La Caixa Foundation (LCF/PR/HR24/00672). The authors thank Dr Nicholas Marzano for insightful comments on the manuscript.

