## Supplementary Material for "ALS-associated mutations in the TDP-43 C-terminal domain alter *in vitro* aggregation kinetics but not prion-like seeding in a cell model"

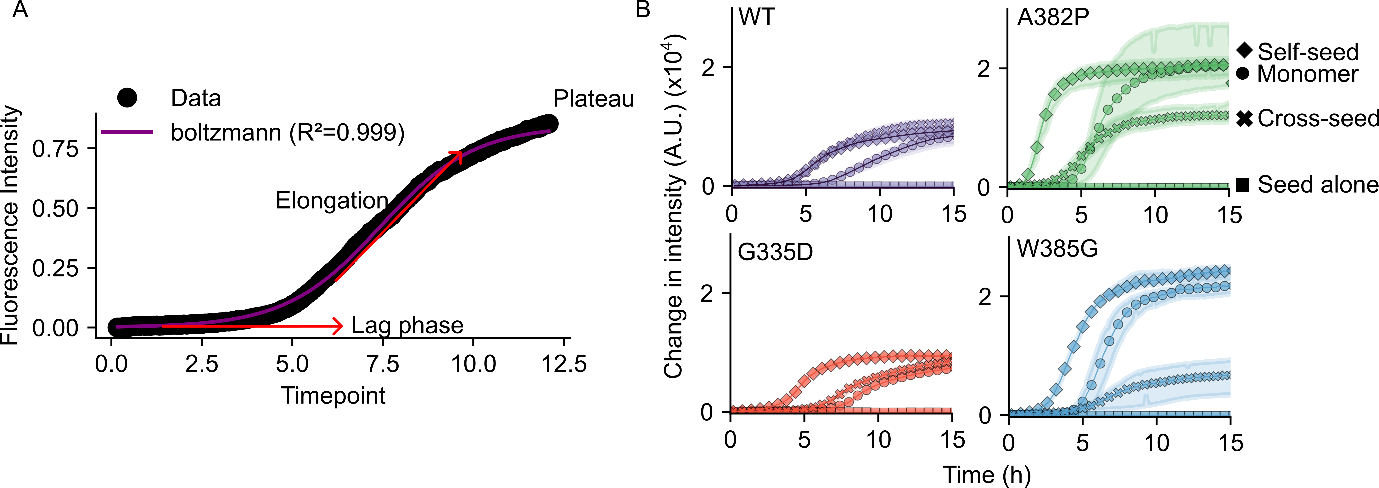
**Supplementary Figure 1. (A)** Example ThT seeding curve of TDP-43^LCD^ monomer fibril formation (black), fitted to a Boltzmann-Sigmoid (purple) and goodness of fit (R^2^). Curve is annotated with the kinetic phases of fibril formation, which are extracted from each curve via the fit parameters. **(B)** TDP-43^LCD^ wild-type (WT, purple) and ALS-associated variants G335D (orange), A382P (green), and W385G (blue) monomer (15 µM) were incubated at 37 ˚C with shaking for 20 h to form fibrils in the presence of 25µM ThT. Representative ThT curves are shown, depicting the change in ThT fluorescence over time when each TDP-43^LCD^ variant was incubated alone (Monomer, circles), with seeds of the same variant (Self-seed, diamonds), or when variant seeds were incubated with WT monomer (cross-seed, ‘x’). Seeds of each variant were also incubated in the absence of any monomer and are shown in each panel (Seed alone, squares). Shaded areas depict the standard error of three technical replicates.

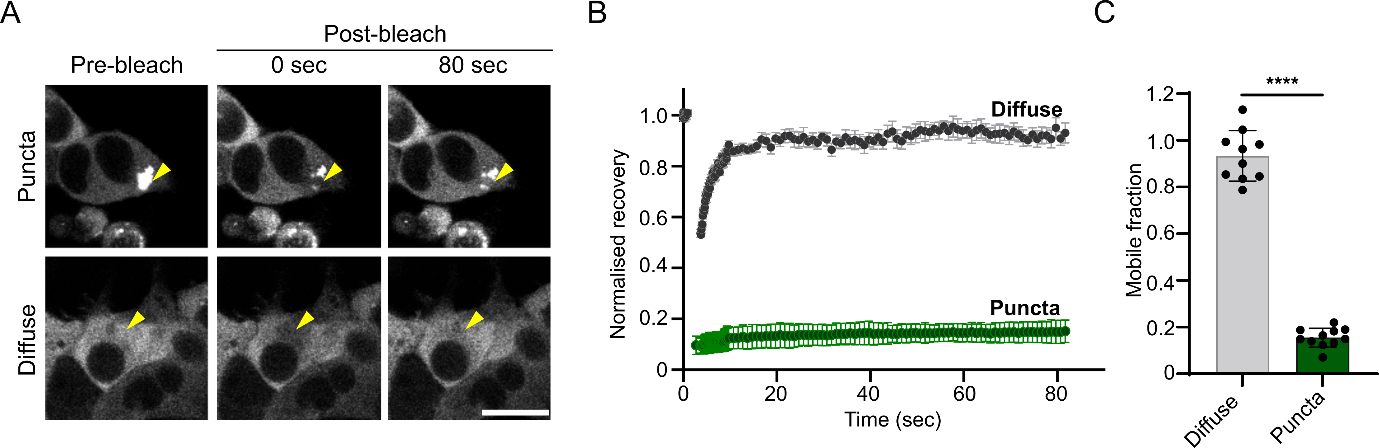
**Supplementary Figure 2.** Fluorescence recovery after photobleaching (FRAP) within TDP-43^dNLS^ cells transfected with pre-formed TDP-43 WT seeds. **(A)** Representative images of TDP-43^dNLS^ cells prior to (‘Pre-bleach’), immediately following (‘Post-bleach’; 0 sec), and after recovery from (‘Post-bleach’; 80 sec) photobleaching. Bleaching occurred in a region of interest with either diffuse or punctate GFP signal, indicated by yellow arrows. **(B)** Mean (+/- S.D.) normalised fluorescence recovery for diffuse (grey) and puncta (green) regions of interest at each time point. **(C)** The mobile fraction calculated from the fluorescence recovery curves shown in (B). Each data point represents the mobile fraction of a single region of interest within different TDP-43^dNLS^ cells. Diffuse: n = 10 cells; Puncta: n=11 cells. Statistical significance shown calculated via Welch’s t-test where **** = p < 0.0001.

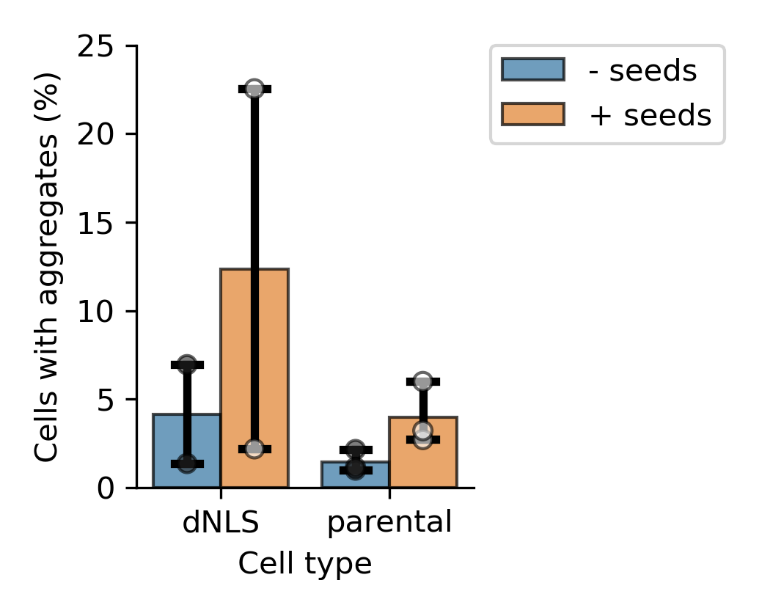

**Supplementary Figure 3**. Raw data used to generate main text figure 2F. TDP-43^dNLS^ or parental HEK293T cells were transfected with 3% (v/v) of TDP-43^LCD^ WT seeds (+seeds) or monomeric protein (-seeds) and incubated for 24 h. Cells were fixed and imaged using confocal microscopy. Aggregates were identified via TDP-43^dNLS^ (GFP signal) or via immuno-staining for N-Terminal TDP-43 in the parental cell line (endogenous TDP-43). The percentage of cells containing aggregates in each cell line is shown. Data points are from independent biological replicates; error bars indicate S.D.

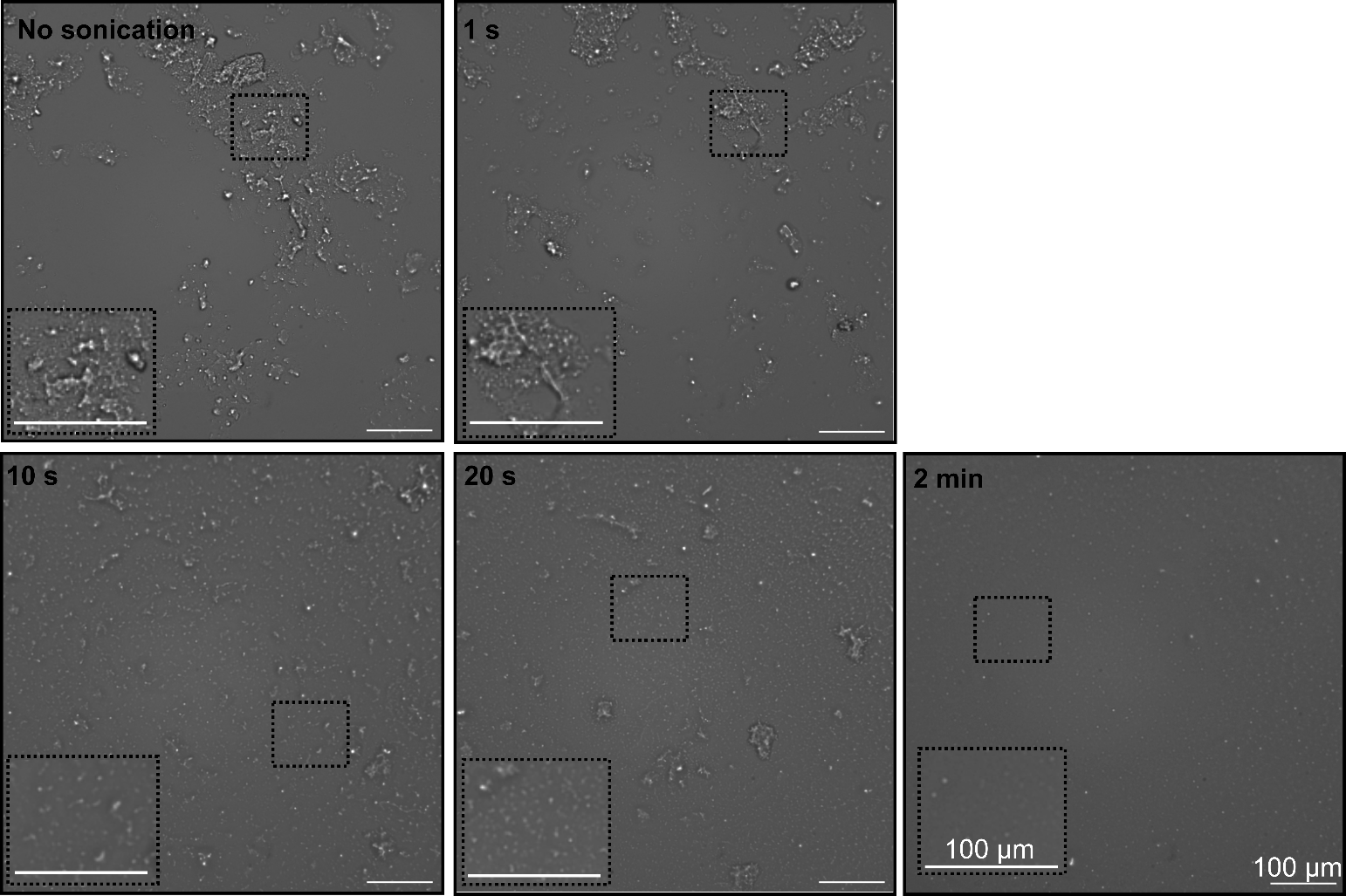

**Supplementary Figure 4.** Example brightfield images showing the effect of sonication on TPD-43^LCD^ WT particle size and distribution. TDP-43^LCD^ WT fibrils were either left unsonicated (‘no sonication’) or probe sonicated for varying lengths of time (1, 10, 20 seconds or 2 minutes) and immediately diluted 1:10 into de-ionised water. The solution was mixed thoroughly and pipetted onto a glass coverslide, dried and imaged to observe sonication-dependent decreases in visible particle size and distribution. Scale bars = 100µm. Inset shows zoomed region indicated by dashed boxes.

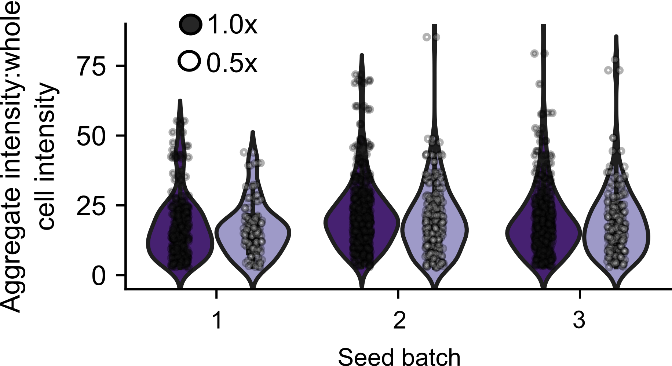
**Supplementary Figure 5.** The amount of TagGFP2-TDP-43^dNLS^ incorporated into puncta does not vary between batches or due to particle dilution. HEK293T cells expressing GFP-tagged TDP-43^dNLS^ were transfected with three different batches of TDP-43^LCD^ WT seeds at equal (1.0×) and half (0.5×) monomeric concentrations for each batch. The mean GFP intensity of each cell and each aggregate within the cell was determined and the ratio of aggregate intensity to whole cell intensity was determined. Data points shown are all cells containing an aggregate, across three independent replicates.

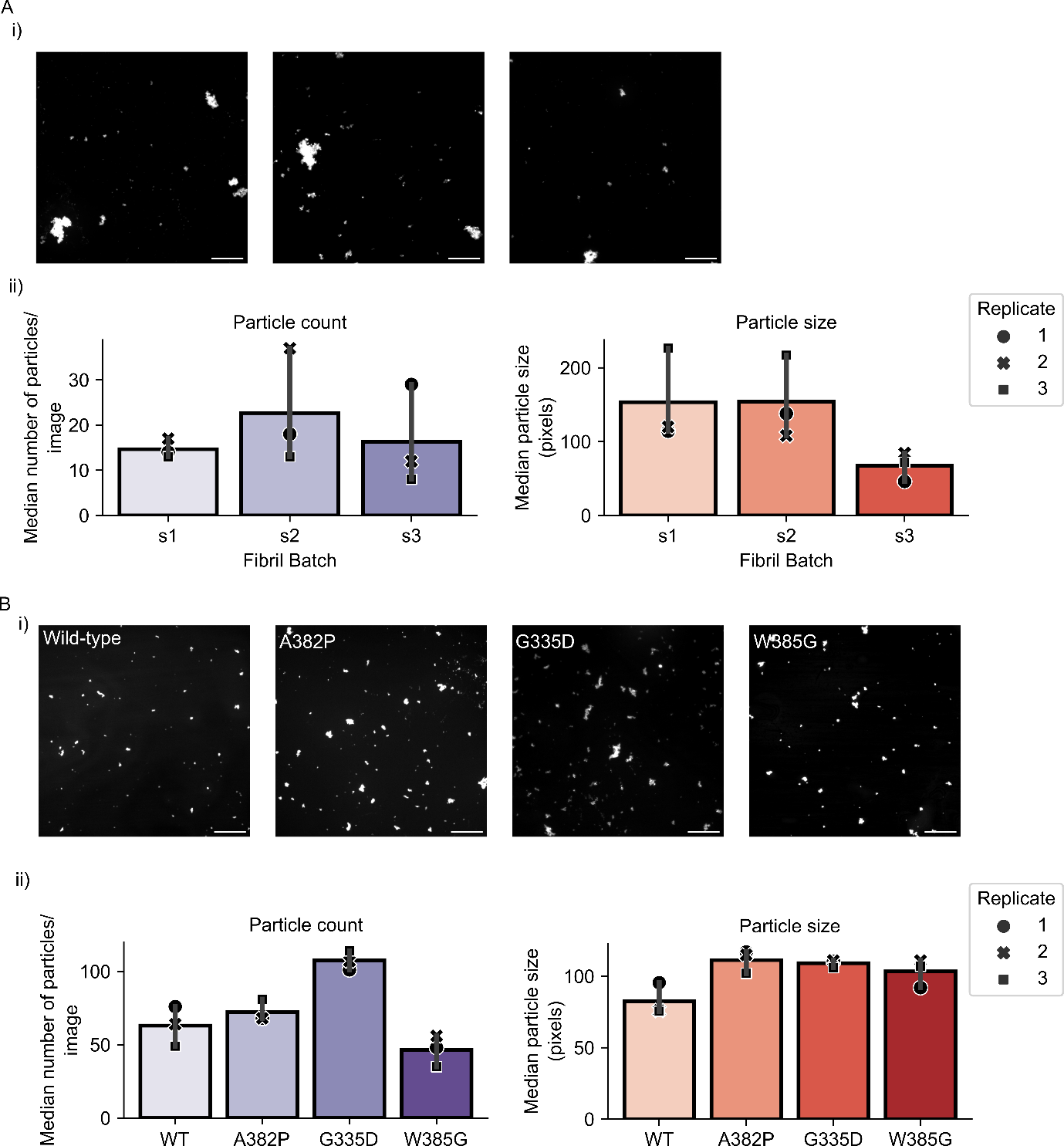

**Supplementary Figure 6. Quantification of the number and size of TDP-43^LCD^ particles in different fibril batches.** Fibrils were formed from **(A)** TDP-43^LCD^ WT and **(B)** TDP-43^LCD^ variants and sonicated to form seeds. The seeds were immediately diluted 1:10 into water containing a final concentration of 10 µM ThT; 2 µL droplets were dispensed in triplicate onto glass coverslides, dried and imaged for ThT fluorescence. Images were taken within each droplet for particle counts and sizes to be quantified. **(i)** Representative images of ThT-positive particles from each fibril batch (from left to right). Scale bars = 100 µm. **(ii)** The ThT-positive particles from (i) were identified using CellProfiler as described in the methods. The number of particles per image and the particle area in pixels was determined and the median across all images was calculated. Data shown are the mean of these values across three independent replicates.

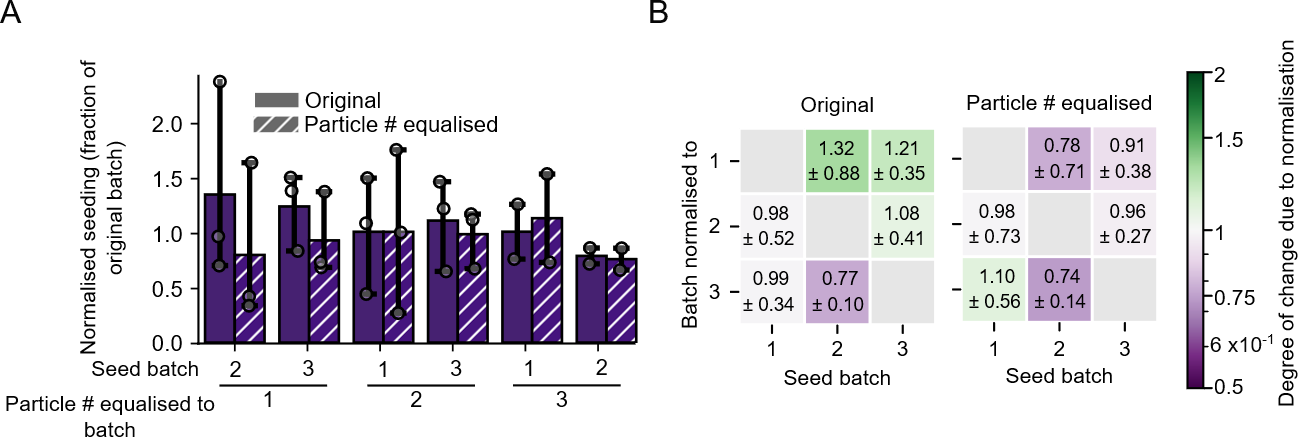

**Supplementary Figure 7. Equalising particle number between TDP-43 WT fibril batches does not equalise seeding propensity. (A)** Effect of transfecting seed batches at equal volumes (i.e. not taking particle concentration into account; Original) or equalised for particle concentration (Particle # equalised). Data are expressed as percentage of cells positive for inclusions relative to the batch used for equalisation. **(B)** Data in (A), where matrices show the mean (+/- S.D.) normalised seeding between batches prior to (‘Original’, left) and after (‘Particle # equalised’, right) particle equalisation. Data shown are from three independent biological replicates.

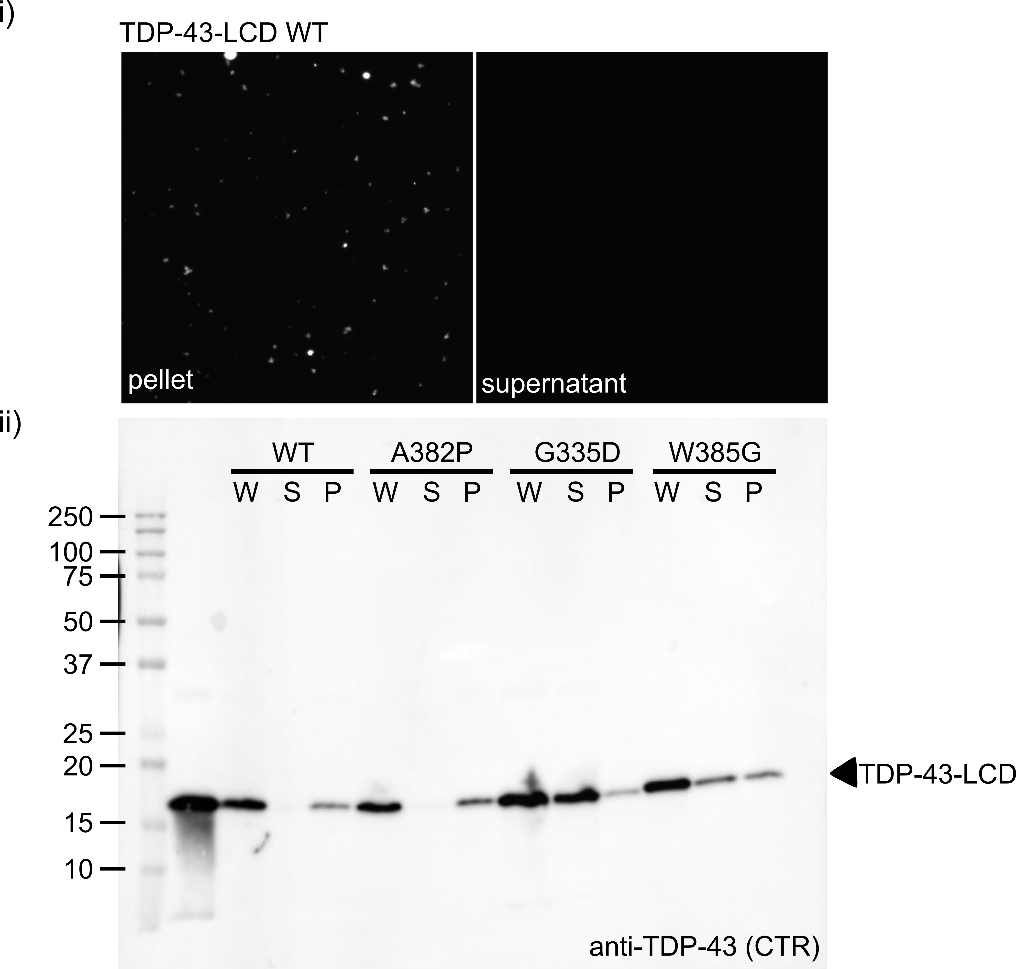

**Supplementary Figure 8.** TDP-43-LCD seeds (WT and variants) were centrifuged to separate large particles (pellet, P) from soluble species (supernatant, S). Samples from the uncentrifuged whole preparation (W), supernatant, and pellet fractions were analysed by (i) ThT fluorescence microscopy following dilution into 10 µM ThT and deposition onto glass coverslips, and (ii) western blotting using an antibody against the TDP-43 C-terminal domain. (i) Representative fluorescence images of WT TDP-43^LCD^ seeds in the pellet (left) and supernatant (right) fractions, shown as an example of the outcome of fractionation. (ii) Immunoblot of TDP-43^LCD^ monomer alone (mon, 15 µM) and the whole, supernatant, and pellet fractions from each variant.

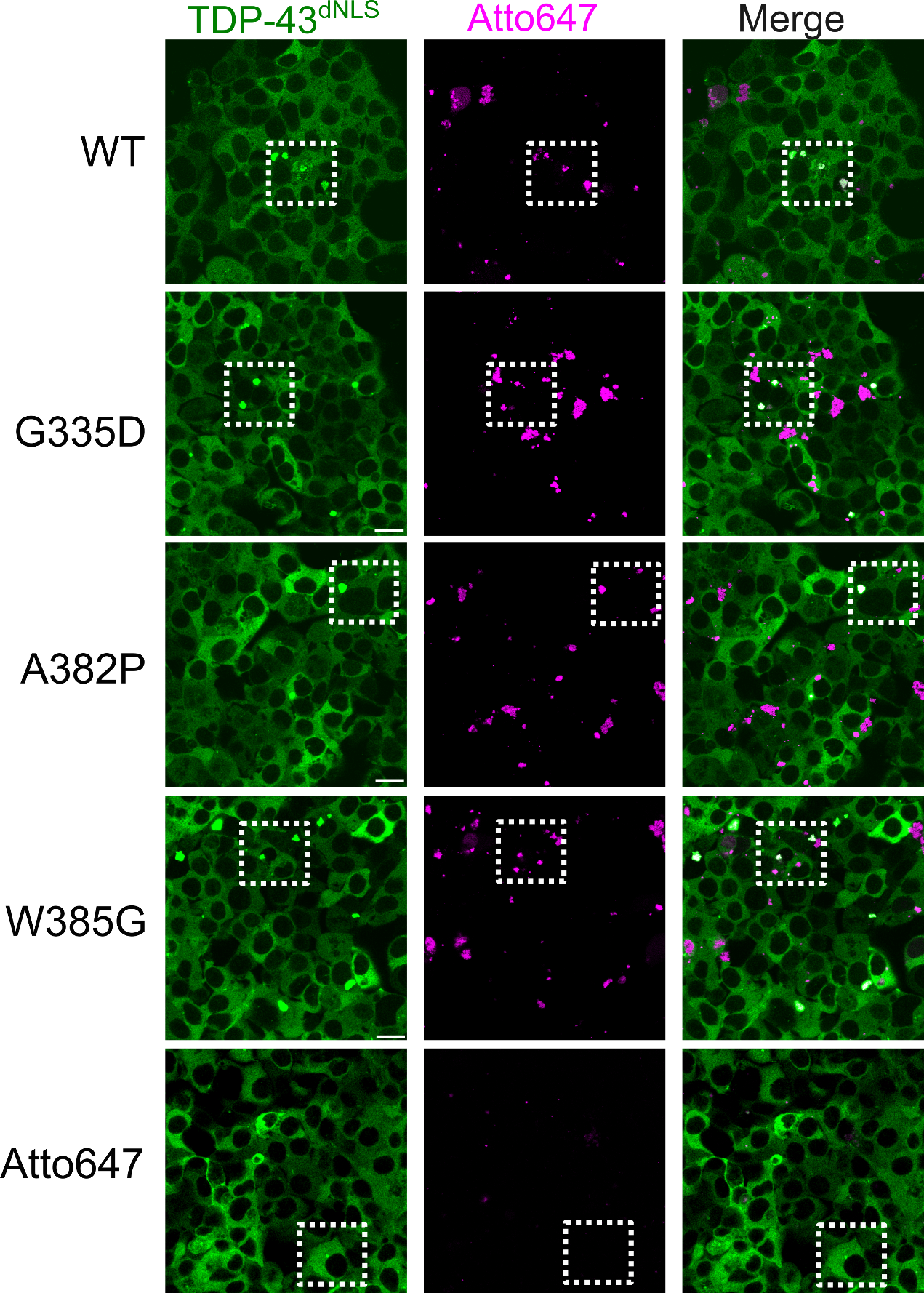

**Supplementary Figure 9.** Atto-647 labelled TDP-43^LCD^ seeds (WT and variants) or Atto-647 alone were transfected into TDP-43^dNLS^ cells. 24 h after transfection, cells were fixed and imaged using confocal microscopy. Images show a representative field of view from each emission channel (TDP-43^dNLS^ (mGFP, green); labelled seeds (Atto-647, magenta)) and an overlay of the two channels (Merge). Boxes on each image highlight the region of the field of view which were presented in Figure 4 of the main text.

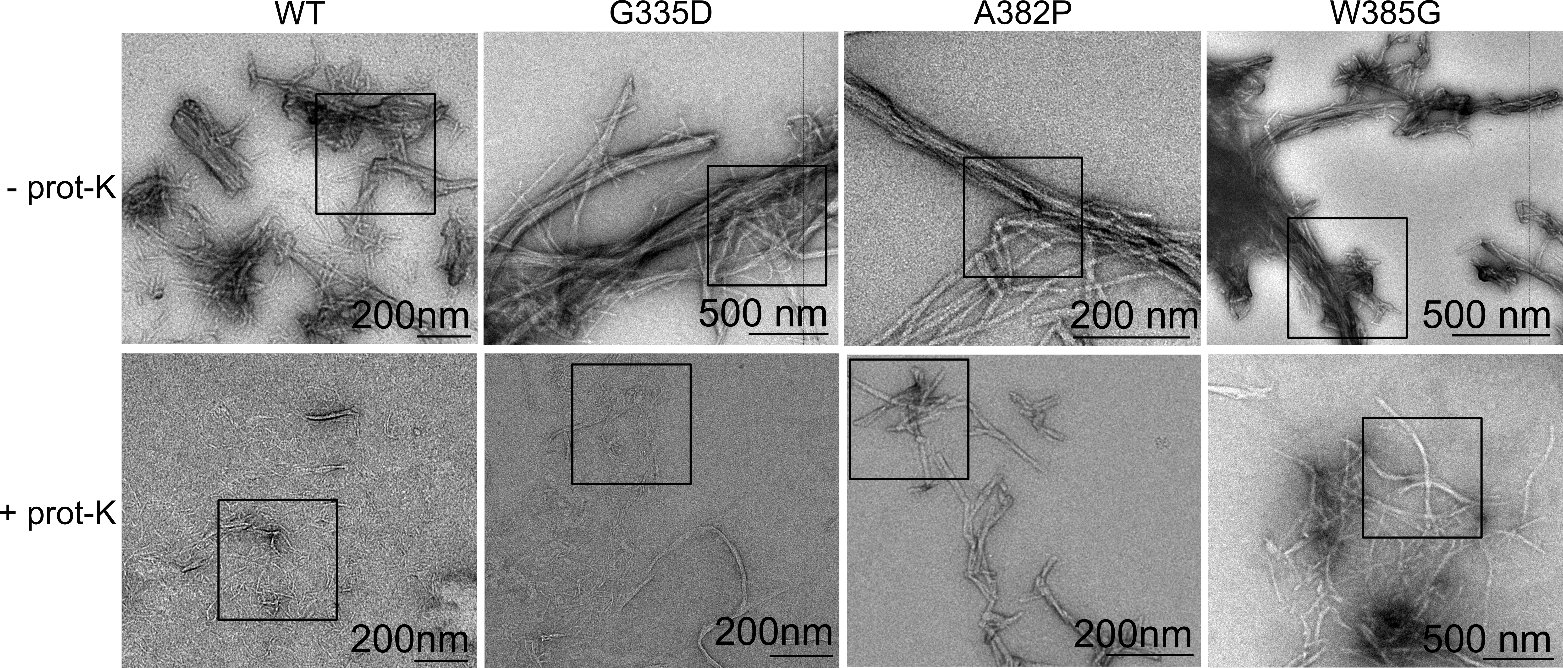

**Supplementary Figure 10.** **TDP-43^LCD^ fibrils are partially digested by proteinase-K.** TDP-43^LCD^ WT or variant fibrils were partially digested using proteinase-K (+ prot-K) or left untreated (- prot-K). Shown are the whole, zoomed-out EM micrographs of the images shown in main Figure 4C. The black boxes overlaid show the region that was shown in the main figure. Scale bars are as shown.
